# Wild-type SPOP promotes AR-V7 expression via SFPQ and is targetable with SPOP inhibition

**DOI:** 10.64898/2026.12.12.773523

**Authors:** Joanina K. Gicobi, Susanna M. Gregory, Kilian van Elten, Nicole A. Becker, Jack B. Korleski, Elizabeth A. Bering, Peter F. Rosen, Anthony J. Tabiim, Jabra G. Zarka, Arunangshu Chakrabarty, Daniel S. Childs, Georges Mer, Elisabeth I. Heath, Hao Xie, Sean S. Park, Oliver Sartor, Haojie Huang, Winston Tan, Fabrice Lucien-Matteoni, Josep Domingo-Domenech, Veronica Rodroguez-Bravo, Emmanuel S. Antonarakis, Scott M. Dehm, Jacob J. Orme

## Abstract

Androgen receptor splice variant 7 (AR-V7) in Prostate cancer (PCa) is a major driver of Androgen Receptor Pathway Inhibitors (ARPI) resistance, causing significant mortality. ARPI resistance is considerably less common in the 6-15% of PCa driven by loss-of-function mutations in Speckle-type BTB/POZ protein (SPOP), a substrate adaptor for the Cullin-3 ubiquitin E3 ligase. Here, we show that SPOP inhibition reduces AR-V7 protein and mRNA levels thereby inducing cell death in ARPI resistant models of PCa. Mechanistically, wild-type SPOP binds and ubiquitinates splicing factor proline-rich (SFPQ) protein, a member of the *Drosophila* and behavior and human splicing (DBHS) family, to favor nuclear localization. SFPQ nuclear localization promotes alternative splicing of *AR* to produce *AR-V7*. Pharmacologic SPOP inhibition decreases SPOP-SFPQ interaction, reduces SFPQ ubiquitination, and alters SFPQ localization, thereby reducing AR-V7 expression. These observations suggest a novel clinical paradigm of SPOP inhibition for patients with ARPI-resistant, *SPOP*-wild type PCa.

## INTRODUCTION

In the United States, more than 300,000 men are diagnosed with prostate cancer (PCa) each year, with the number of cases expected to double by 2040 [1, 2]. The standard of care treatment for metastatic PCa comprises androgen deprivation therapy (ADT) and Androgen Receptor pathway inhibitors (ARPI). Most metastatic PCa eventually develops resistance to ADT and ARPI, which is a significant cause of death in men with prostate cancer.

Androgen receptor (AR) is an intracellular hormone receptor that dimerizes and translocates to the nucleus upon androgen binding to its COOH-terminal ligand-binding domain (LBD) [3, 4]. In the nucleus, AR dimers bind to androgen response elements (AREs) on the DNA, driving the expression of target genes such as *KLK3* and *TMPRSS2.* This activity has been shown to promote PCa growth [5–7]. Conversely, ARPIs such as enzalutamide (Enz) bind to the AR ligand binding domain, thereby preventing androgen binding and AR signaling [8]. ARPI therapy resistance is driven by multiple mechanisms including an increase in expression of AR splice variant AR-V7. AR-V7 lacks the ligand-binding domain, drives androgen-independent AR signaling and promotes prostate cancer (PCa) progression despite treatment [9, 10]. Therapies targeting AR-V7 have gained remarkable interest in the clinic, but there is currently no approved AR-V7-targeted therapeutic [11].

SPOP is a substrate adaptor of the Cullin3-based E3 ubiquitin ligase and is expressed in all human cells [12]. The structure of SPOP contains an N-terminal MATH substrate binding domain, a central BTB domain for dimerization and interaction with Cullin3, and a C-terminal BACK domain for higher-order SPOP oligomer formation [12–14]. SPOP recognizes its target proteins via a serine/threonine-rich five-amino acid residue SPOP-binding consensus (SBC) motif, φ-π-S-S/T-S/T (φ is a nonpolar residue, π is a polar residue). SPOP-mediated protein ubiquitination results in either proteasomal protein degradation or change in function or localization depending on the type of ubiquitination [14]. In prostate cancer, SPOP plays a central role in AR regulation, mainly by ubiquitinating AR for subsequent proteasomal degradation [15, 16]. Cancer-associated *SPOP* mutations can either impair or enhance the ubiquitination of specific substrates, resulting in substrate-dependent loss- or gain- of function effects [17]. Generally, SPOP acts as a tumor suppressor in PCa, where single nucleotide variant loss-of-function mutations drive up to 15% of cases [18, 19]. In contrast, gain-of-function *SPOP* mutations have been shown to promote endometrial cancer growth [19, 20]. *SPOP*-mutant PCa are remarkably sensitive to ARPI treatment [19, 21, 22]. Given this increased susceptibility and the opposing roles of *SPOP* gain- and loss-of-function mutations in cancer, we sought to elucidate the underlying molecular mechanism and find ways to extend therapeutic benefit of *SPOP* loss to the 85-94% of patients with PCa that retain wild-type *SPOP*.

In this study, we show that SPOP targets SFPQ (PSF), a member of the *Drosophila* and behavior and human splicing (DBHS) family, for ubiquitination via mixed-linked ubiquitination. SFPQ is a multifunctional RNA-binding protein involved in various cellular processes, including transcriptional regulation, alternative splicing, RNA transport, and R-loop resolution [23–25]. Here, we identify and detail a previously unrecognized paradox, where wild-type SPOP promotes AR-V7 production and protein expression via SFPQ ubiquitination, driving resistance to ARPI in PCa. These findings posit SPOP inhibition as a potential therapeutic strategy to prevent or reverse ARPI resistance in the 85-94% of PCa that retain wild-type *SPOP*.

## RESULTS

### ARPI resistant prostate cancer cells are sensitive to SPOP inhibition

The prevailing *SPOP* paradigm in prostate cancer is loss-of-function driven by MATH domain mutations [18, 19, 26]. Dominant loss-of-function *SPOP* mutations drive PCa progression but also predict improved response to ADT and ARPI [21, 22, 27]. SPOP loss increases ARPI sensitivity through multiple mechanisms, including increased AR availability [15–17, 28]. Using the commercially available competitive inhibitor of SPOP, SPOP-IN-6b (SPOPi) [29–31], we sought to test whether SPOP inhibition would sensitize PCa cell lines to Enz, as this could clinically translate to the 85-94% of patients with wild type *SPOP*. We treated androgen pathway modulation-naïve/sensitive (APMN/S, formerly known as hormone sensitive prostate cancer) cells (LNCaP), ARPI-sensitive androgen pathway modulation-resistant (APMR, also formerly known as castration resistant prostate cancer) cells (C4-2), and ARPI-resistant APMR (22Rv1) cells with increasing concentrations of SPOPi and measured cell survival. ARPI-resistant 22Rv1 cells were more sensitive to SPOPi than C4-2 or LNCaP cells (**Fig. 1A-B**). To confirm 22Rv1 dependence on SPOP, we performed *SPOP* CRISPR knockout in both C4-2 and 22Rv1 cells. In C4-2 cells, both empty vector and *SPOP*-null cell lines were established. In 22Rv1 cells, empty vector lines and alternative target knockout colonies grew; however, it was not possible to establish *SPOP*-null 22Rv1 cell lines despite multiple independent attempts **(Supplementary Fig. S1A, B)**. ARPI resistance marks a significant clinical divide in advanced PCa. To test the synergy between SPOPi and standard of care

**Fig 1.**
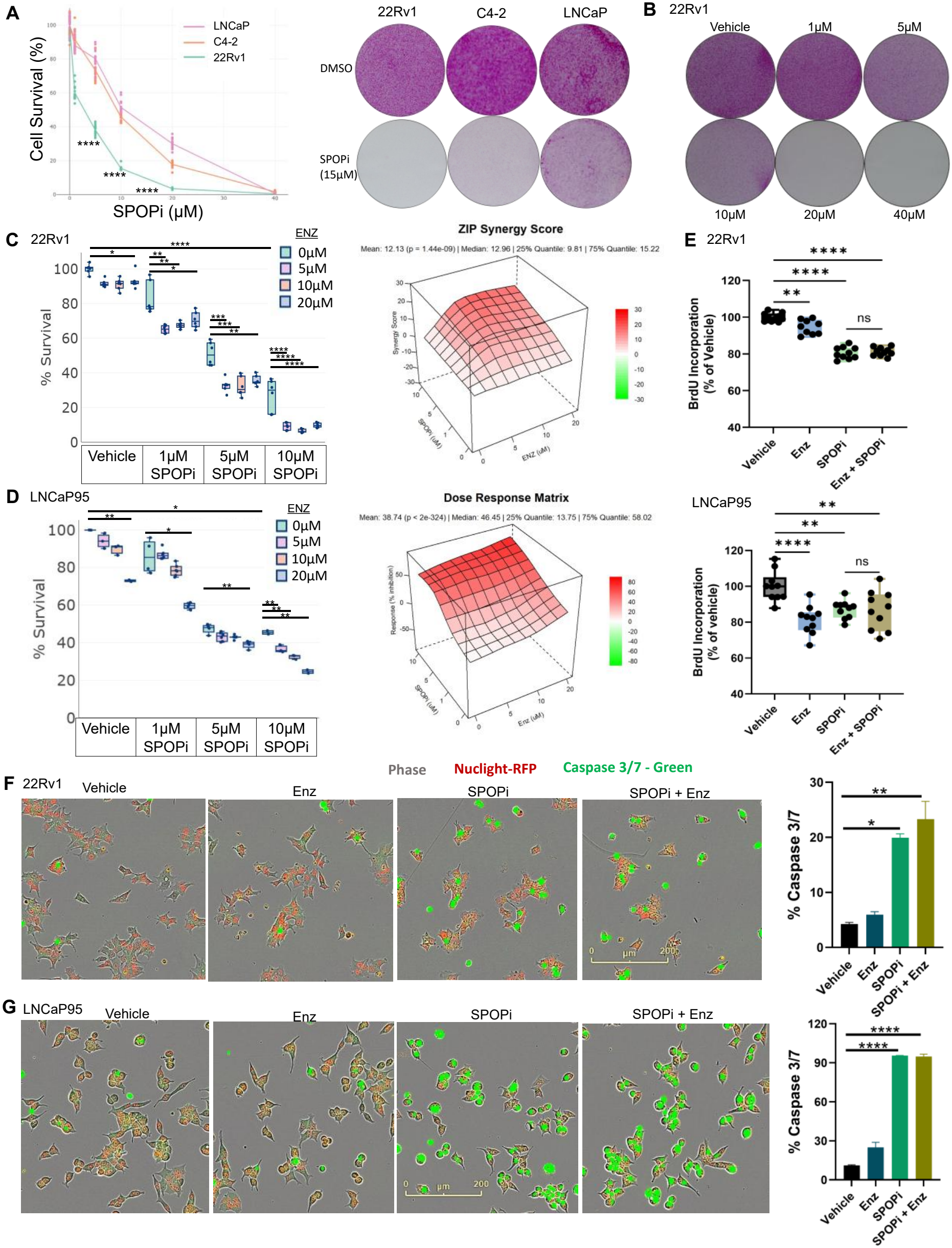
ARPI resistant prostate cancer cells are sensitive to SPOP inhibition. **(A-B)** Dose-response curves for SPOP-IN-6b (SPOPi) treatment (DMSO, 5 µM, 10 µM, 15 µM, 20 µM, and 40 µM) in LNCaP, C4-2, and 22Rv1 cells measured by sulforhodamine B (SRB) assay (left) and images of cells treated with 15 µM of SPOPi for 5 days (right). 22Rv1 (IC50 3.83 µM, 95% CI 2.46-5.19), C4-2 (10.6 µM, 95% CI 9.34-11.90), and LNCaP (23.6 µM, 95% CI 10.48-36.77) (p<0.00001). **(C-D)** Percentage cell survival after increasing enzalutamide (ENZ) concentrations with vehicle or SPOPi in 22Rv1 and LNCaP95 respectively with the ZIP synergy score on the right. **(E)** 22Rv1 and LNCaP95 cells were cultured overnight and treated with 10 µM of SPOPi or 10 µM of Enz or combination, and in addition, BrdU to measure cells proliferation and incubated at 37°C for 24hrs before BrdU staining and absorbance readout. **(F-G)** 22Rv1 and LNCaP95 cells were plated overnight. Next day the cells were treated with 10 µM of SPOPi or 10 µM of Enz or combination, and in addition, NucLight (red) for nuclear staining and caspase 3/7 for apoptosis measurement. The cells were imaged by Incucyte every 4 hours for 48 hours. Statistical analysis by unpaired t-test. Boxes represent quartiles, error bars represent SEM, and points represent individual biological replicates. p-values <0.05 (*), <0.01 (**), <0.001(***), and <0.0001(****) were considered significant. DMSO = Dimethyl sulfoxide SRB, ENZ = enzalutamide, SRB = sulforhodamine B.

Enz, we treated ARPI-resistant 22Rv1 cells with increasing doses of Enz and SPOPi and measured cell survival. In the absence of SPOPi, Enz treatment minimally affected 22Rv1 survival and, as observed previously, SPOPi led to significant reduction in 22Rv1 survival. At all concentrations of SPOPi, we found significant further reduction in 22Rv1 survival on Enz treatment (**Fig. 1C**), with zero interaction potency (ZIP) analysis revealing a synergistic interaction between SPOPi and Enz (**Fig. 1C**, right). To confirm these observations in a separate ARPI-resistant APMR model, we next treated ARPI-resistant LNCaP95 cells with increasing concentrations of Enz and SPOPi and measured cell survival. In the absence of SPOPi, high-dose Enz treatment reduced cell survival somewhat at 20 µM. SPOPi further reduced survival at increasing doses (**Fig. 1D**). ZIP testing showed synergy of SPOPi and Enz in this model as well (**Fig. 1D**, right). These data indicated that, paradoxically, SPOP inhibition induced ARPI sensitivity in ARPI-resistant PCa cells. We investigated whether SPOPi alone or in combination with Enz reduces cell proliferation and/or induces cellular apoptosis. SPOPi treated cells (with or without Enz) showed significant reduction in proliferation as indicated by BrdU incorporation compared to control cells (**Fig. 1E**). Further, we treated 22Rv1 and LNCaP95 with SPOPi alone or in combination with Enz, then simultaneously labeled them with Nuclight Rapid Red dye (red nuclear marker) and Caspase 3/7 dye (green) and imaged cells every 4 hours using Incucyte for 48 hours. SPOPi reduced cell growth significantly **(Supplementary Fig. S1C)** and led to increased caspase 3/7 release (**Fig. 1F, G**). Taken together, our findings suggest that, in this context, SPOP contributes to PCa cell survival and resistance to ARPI therapy. To assess the clinical relevance of these findings, we analyzed the TCGA (APMN/S [32]) and Stand Up to Cancer (SU2C/PCF [33], APMR) cohorts and found that higher *SPOP* transcript levels were associated with poorer overall survival in both cohorts (**Supplementary Fig. S1D**).

### SPOP inhibition and SPOP activity alter spliceosome activity in PCa

The above observations pose a paradox. Although SPOP is classically regarded as a tumor suppressor in PCa, SPOP inhibition triggered significant cell death in ARPI-resistant cell lines and synergized with Enz (**Fig. 1**). We hypothesized that SPOP may exert context-dependent oncogenic activity in PCa, contrasting with its classical tumor-suppressive role. In ARPI-resistant prostate cancer, multiple mechanisms drive therapy resistance [9–11]. We reasoned that to overcome this resistance and trigger cell death in 22Rv1, SPOPi may target a known resistance mechanism such as AR-V7 expression. To investigate the molecular changes associated with SPOPi treatment in ARPI-resistant cells, we treated 22Rv1 cells with vehicle or SPOPi and performed RNA sequencing to identify differentially expressed genes. The most significantly upregulated and downregulated genes are shown in **Supplementary Fig. S2A-C**. We performed Gene Ontology (GO) analysis of the top downregulated and upregulated genes upon SPOP inhibitor treatment. SPOPi treatment significantly affected mRNA processing and spliceosome components in these cells, suggesting a potential role for SPOP in RNA splicing regulation in 22Rv1 (**Fig. 2A-B**). To that end, we sought to determine whether in real-world data, elevated wild-type SPOP activity contributes to PCa treatment resistance and mortality. To establish a surrogate measure of *SPOP* activity, we leveraged uterine cancer, in which gain-of-function *SPOP* mutations occur in approximately 4% cases [19, 20]. We characterized curated Uterine Corpus Endometrial Carcinoma (UCEC) TCGA transcriptomic data [34] in patients with activating *SPOP* mutations versus wild-type *SPOP* and identified 200 highly upregulated transcripts (**Fig. 2C**, **Supp. Table 1**). Among the top 10 most upregulated transcripts were *SOX2* and *RALA*, whose role in promoting PCa lineage plasticity and progression is documented [35, 36]. Using these 200 upregulated transcripts, we generated a SPOP activity signature and applied it to separate cohorts of APMN/S PCa (TCGA PRAD [32]), and APMR (PCF/SU2C) [33] PCa. We divided patients by median SPOP signature and plotted progression-free survival (PFS) in APMN/S and overall survival (OS) in APMR PCa. We observed that patients with higher SPOP signatures experienced inferior PFS in APMN/S PCa (HR 2.2 [95% CI 1.43-3.41], p=0.004) and inferior OS in APMR PCa (HR 2.18 [95% CI 1.18-4.00], p=0.01) (**Fig. 2D-E**). An alternative SPOP signature score using the 200 most downregulated transcripts in *SPOP-*mutant UCEC showed similar results (**Supplementary Fig. S2D**). Further, we sought to determine the cellular processes associated with therapy resistance. We performed Gene Ontology (GO) analysis of patients in the TCGA PRAD and PCF/SU2C datasets comparing PCa with SPOP signatures above or below the median. Post-transcriptional regulation and mRNA processing were significantly different between the two groups (**Supplementary Fig. S3A**). To determine whether SPOP signature is associated with changes in spliceosome activity as observed with our bulk RNA sequencing, we used the KEGG spliceosome signature from MSigDB to compute a spliceosome pathway activity score per sample (mean z-scored expression of spliceosome genes) and compared SPOP signature high versus low tumors by median in both TCGA-PRAD and PCF/SU2C datasets. SPOP signature associated strongly with MSigDB spliceosome signatures in both datasets (slope 0.585, R^2^=0.176, p=1.7*10^-22^ and slope 1.281, R^2^=0.322, p=4.8*10^-24^, respectively) (**Supplementary Fig. S3B**). These findings corroborated our previous bulk RNA sequencing observations in 22Rv1 cells, further supporting a potential role for SPOP in the regulation of RNA splicing in PCa. Metastatic spread represents a key event in PCa progression and evolution. We sought to determine whether SPOP activity changes with metastatic spread by analyzing data from localized and metastatic prostate cancer samples [32]. SPOP signature scores were significantly higher in metastatic sites versus localized sites (median 0.259 versus −0.093, p=0.0004) (**Supplementary Fig. S3C**). Collectively, these transcriptomic analyses link higher SPOP signature scores to metastatic progression, poorer clinical outcomes, and increased expression of spliceosome-related genes in PCa.

**Fig 2.**
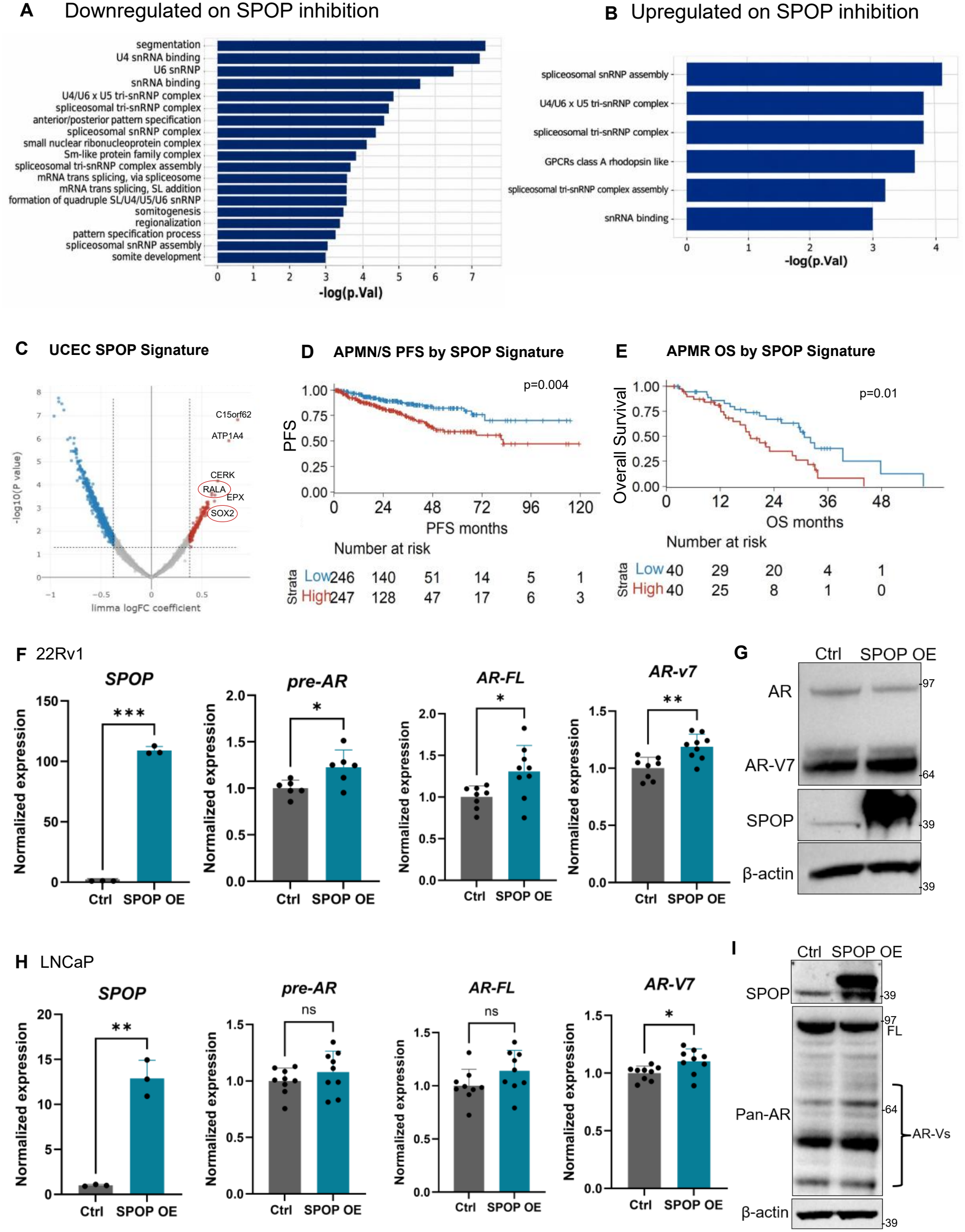
SPOP inhibition and SPOP activity alter spliceosome activity in PCa. **(A-B)** Gene Ontology analysis of genes downregulated (A) and upregulatedv(B) after SPOPi treatment, showing perturbation of mRNA-processing and spliceosome-associated programs. **(C)** Volcano plot from TCGA UCEC comparing tumors with activating SPOP mutations versus SPOP-wild-type tumors after adjustment for UCEC subtype. The 200 most upregulated genes measurable in prostate cancer datasets were used to define the SPOP activity signature. **(D-E)** Kaplan-Meier analyses of SPOP signature-high versus SPOP signature-low tumors, split by median values, in TCGA PRAD hormone-sensitive prostate cancer (APMS; progression-free survival) and PCF/SU2C androgen pathway modulator resistannt (APMR; overall survival). SPOP signature-high status was associated with inferior PFS in TCGA PRAD (HR 2.20, 95% CI 1.43-3.41; p=0.004) and inferior OS in PCF/SU2C APMR (HR 2.12, 95% CI 1.15-3.91; p=0.01). **(F-I)** 22Rv1 cells and LNCaP cells were electroporated with contorl plasmid versus SPOP overexpressing plasmid and cultured for 24hrs (for qPCR analysis) and for 48hrs (for western blot analysis).

*AR-V7* is a common alternative splice variant of *AR* that promotes ARPI resistance [9, 10]. Patients with PCa that express AR-V7 experience inferior OS [11]. To explore whether SPOP alters AR splicing, we transfected 22Rv1 cells with *SPOP* plasmid and measured *AR* and *AR-V7* mRNA levels as well as AR and AR-V7 protein levels. SPOP overexpression for 24hrs increased the transcripts of pre-AR, AR-FL and AR-V7 significantly (**Fig. 2F**). This was translated to an increase in AR-V7 expression at the protein level (**Fig. 2G**). In a similar manner, SPOP overexpression in LNCaP cells (ARPI sensitive cell line) increased *AR-V7* mRNA expression and increased *AR* variant expression at protein level (**Fig. 2H, I**). Overall, these data suggest that SPOP activity promotes ARPI resistance via spliceosomal alterations that increase *AR-V7* production.

### SPOP inhibition reduces AR-V7 expression

AR splice variant 7 (AR-V7) lacks LBD and is constitutively active, driving cancer progression despite ARPI treatment. Additionally, AR-V7 lacks a canonical SPOP SBC motif that is only present in the hinge domain of AR-FL for negative regulation via proteasomal degradation by SPOP (**Fig. 3A**). However, a weak motif present in the NTD mediated a strong interaction between SPOP and AR-V7, implying a potential regulation of AR-V7 by SPOP (**Supplementary Fig. S3D**). In the PCF/SU2C subset of patients with ARPI-resistant APMR PCa, SPOP signature positively correlated with *AR-V7* transcript expression (beta 1.27, p=0.024) (**Fig. 3B**). In the ARPI-naïve subset, SPOP signature and *AR-V7* transcripts were not correlated. To determine whether SPOPi influences AR-V7 protein expression, we treated 22Rv1 and LNCaP95 cells with increasing concentrations of SPOPi and measured AR-V7 levels. We observed a dose-dependent reduction in AR-V7 protein levels on SPOPi treatment (**Fig. 3C**). Further, at both 4hrs and 24hrs, SPOPi reduced protein expression of AR and its target genes in 22Rv1 cells, implicating the loss of critical genes expression as the cause of cell death (**Supplementary Fig. S3E**). Similarly, SPOPi reduced AR-V7 protein levels in ARPI-resistant C4-2-ENZ-R cells (**Fig. 3D, Supplementary Fig. S3F**). At the transcriptional level, SPOPi decreased expression of *AR-FL, AR-V7* but not *pre-AR* with the increase in DAXX transcript levels serving as a positive control (**Fig. 3E, Supplementary Fig. S3G and S2H**). *AR-V7* transcripts decreased further with SPOPi, which translated to a higher *AR/ARV7* ratio, partially explaining Enz sensitization (**Supplementary Fig. S2I**). Similar results were observed in LNCaP95 cells with a steeper decrease in *AR-V7* transcripts and higher *AR/ARV7* ratio (**Fig. 3F, Supplementary Fig. S3I**). While previous attempts to knock out *SPOP* in 22Rv1 cells were unsuccessful, LNCaP95 *SPOP* knockouts showed decreased AR-V7, further supporting the role of SPOP in AR-V7 regulation (**Fig. 3G, H**). These findings, further supported by the enrichment of spliceosome-related signatures in our earlier RNA-seq analysis, suggest that SPOP inhibition suppresses AR-V7 expression at the post-transcriptional level, potentially by modulating alternative splicing of *AR*.

**Fig 3.**
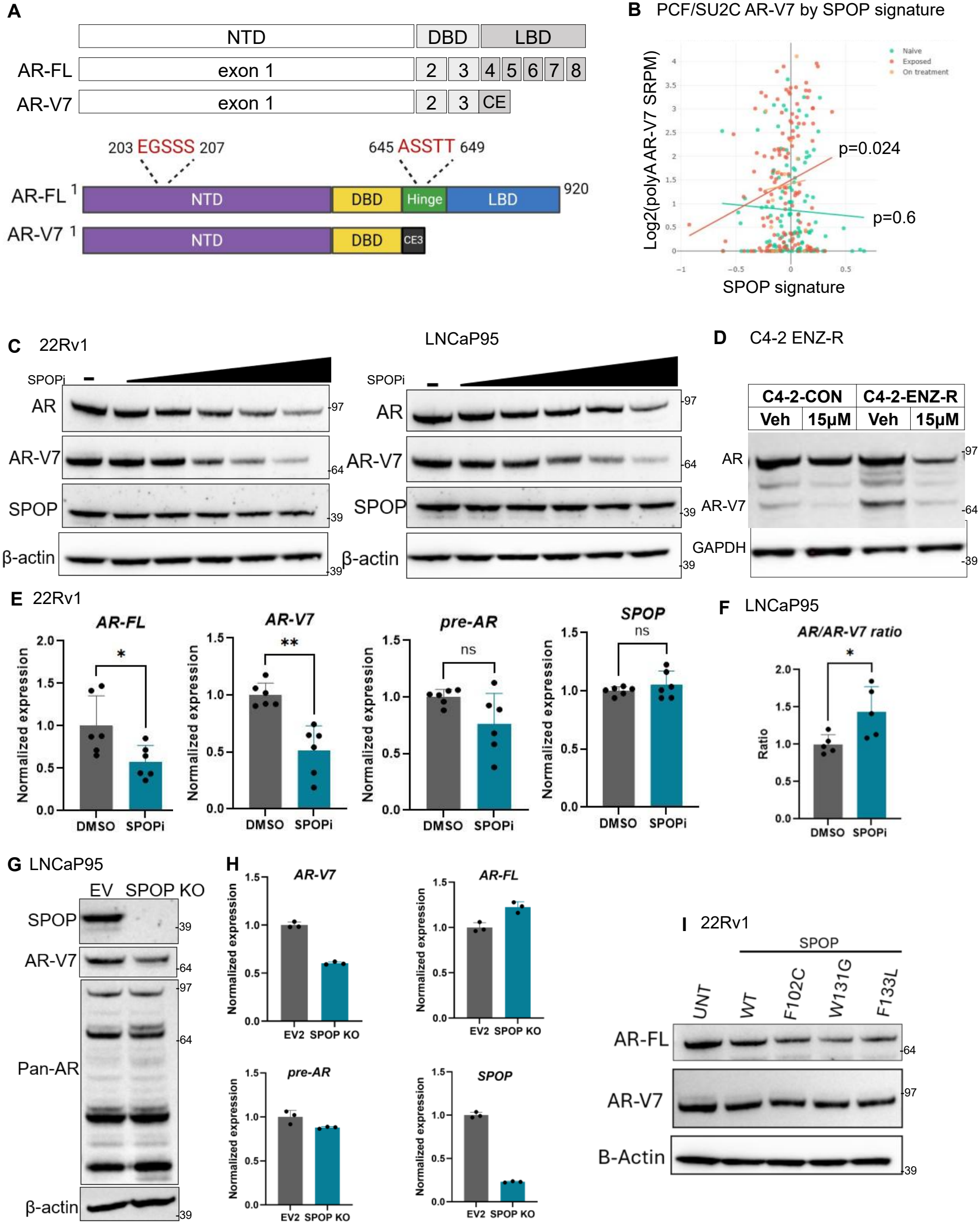
SPOP inhibition reduces AR-V7 expression. **(A)** Schematic of full-length *AR* and *AR* splice variants, highlighting loss of the ligand-binding domain in AR-V7, and the canonical SPOP SBC motif. **(B)** Analysis of SPOP signature versus AR-V7 expression in APMR in the PCF/SU2C in ARPI-resistant versus ARPI-naïve tumors. **(C-D)** Western blot analysis of AR-V7 protein after treatment with increasing concentrations of SPOPi (DMSO, 2.5 µM, 5 µM, 10 µM, 15 µM, and 20 µM) in 22Rv1, LNCaP95; and C4-2 ENZ-R cells treated with 15 of SPOPi versus DMSO control. **(E)** RT-qPCR measurement of *SPOP, pre-AR, AR-FL*, and *AR-V7* transcript abundance after SPOPi (20 µM) treatment in 22Rv1 cells for 24hrs. **(F)** The ratio of *AR/AR-V7* trascripts in LNCaP95 treated with 20 µM of SPOPi or control DMSO. **(G-H)** Western blot and RT-qPCR analysis of *AR-V7* expression in LNCaP95 with SPOP knock out in comparison to the empty vector (EV) control (qPCR data are technical replicates). **(I)** Western blot analysis of AR-V7 and AR-FL in 22Rv1 cells treated with wild type *SPOP* or *SPOP* mutants for 48hrs before lysates collection. Statistical analysis by unpaired t-test. Boxes represent quartiles, error bars represent SEM, and points represent individual biological replicates. p-values <0.05 (*), <0.01 (**), <0.001 (***), and <0.0001 (****) were considered significant.

While *SPOP*-knockout 22Rv1 cells were not viable (**Supplementary Fig. S1A**), SPOP knockdown using silencing RNAs (siRNAs) slightly decreased AR and AR-V7 protein expression but did not significantly change the transcripts of *pre-AR, AR-FL* or *AR-V7* at 24hrs post electroporation in 22Rv1 cells (**Supplementary Fig. S4A-C**). Although we did not see a reduction in the transcripts in our experiments, previous studies have reported decreased *AR* and *AR-V7* transcripts in 22Rv1 cells upon *SPOP* knockdown [37]. Based on these findings, we sought to determine how common PCa *SPOP* mutations might affect AR and AR-V7 in 22Rv1 cells. Both AR and AR-V7 protein levels slightly decreased in F102C, F133L, or W131G SPOP-mutant transfected 22Rv1 cells (**Fig. 3I**). Overall, these data show that wild-type SPOP drives AR-V7 expression in ARPI-resistant cell lines and that SPOP inhibition suppresses it.

### SPOP interacts with spliceosome component SFPQ to regulate AR-V7 expression

The above observations suggest that SPOP plays a role in ARPI resistance by regulating *AR* alternative splicing. Given the changes we observed at the mRNA transcript level following SPOP inhibition (**Fig. 2**) and the known genesis of AR-V7 as a splice variant, we reasoned that SPOP may target a spliceosome component to drive the alternative splicing activity of *AR*. Previous mass spectrometry screens from our collaborators identified SPOP binding partners [38] and previous CRISPR screens have identified mediators of AR-V7 production [39]. We subsequently compared hits from the above screens with known transcription regulatory binding proteins (GO:0000976).

Among these candidates, splicing factor proline and glutamine rich (SFPQ) was the only factor common to all three groups (**Fig. 4A**). SFPQ is a known component of the spliceosome and has previously been shown to regulate the expression of *AR* and *AR-V7* [*40–42*]. In line with this, high *SFPQ* expression was associated with elevated AR-V7 in the SU2C cohort (**Fig. 4B**). To determine how SFPQ influences AR splicing, we knocked down SFPQ with siRNA in 22Rv1 cells. *SFPQ* knockdown increased *AR-V7* expression significantly but did not change *AR-FL* expression on the mRNA level at 24 hours (**Fig. 4C**). However, both AR-FL and AR-V7 were reduced at the protein level (**Fig. 4D**). This was recapitulated in LNCaP95 cells as well, where *AR-V7* transcripts increased significantly and AR-V7 was reduced at the protein level (**Supplementary Fig. S5A and S5B**). We next asked whether SFPQ overexpression is sufficient to drive differential AR-FL and AR-V7 expression in 22Rv1 and LNCaP95 cells. *SFPQ* overexpression increased *AR-FL* and decreased *AR-V7* transcripts (**Fig. 4E, Supplementary Fig. S5C**). These changes were reflected in protein levels, with SFPQ-overexpressing cells showing lower AR-V7 and higher AR-FL levels (**Fig. 4F**). Based on our data, SFPQ positively regulates AR-FL expression, and may favor *AR-FL* transcript generation during alternative splicing. Given the multifaceted role of SFPQ in the cell, we wondered whether its perturbation affected SPOP expression. We observed a significant increase in SPOP transcripts with minimal changes in protein expression upon SFPQ knockdown, and overexpression did not affect SPOP expression (**Fig. 4G-H, Supplementary Fig. S5D and S5E**). Similar to our attempts to generate SPOP knockouts in 22Rv1s, we were unable to establish SFPQ knockouts in these cells. Loss of either protein is associated with impaired cell growth (**Supplementary Fig. S5F and S5G**). Overall, these findings suggest that SFPQ is indispensable in an APMR cell model of prostate cancer.

**Fig 4.**
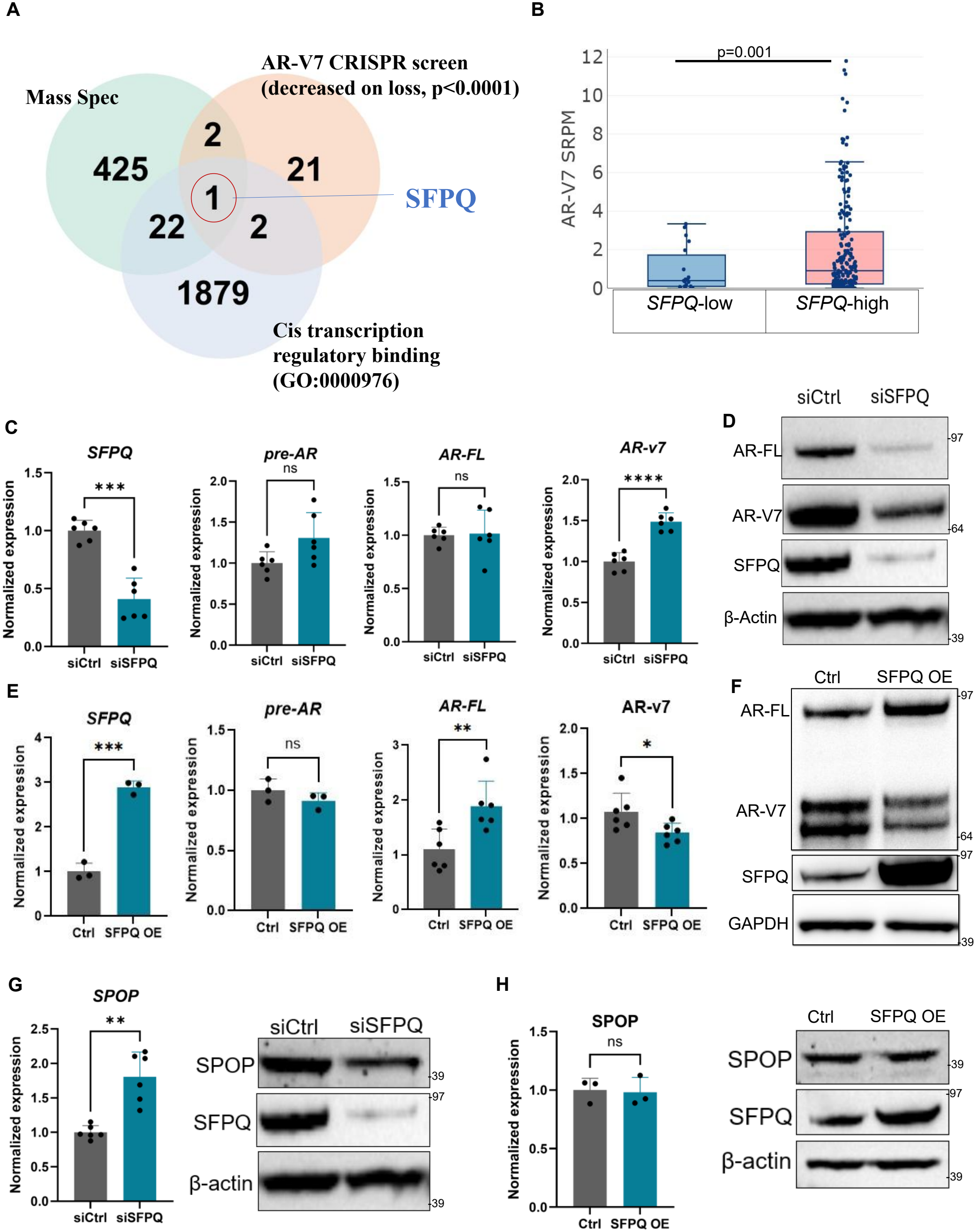
SPOP interacts with spliceosome component SFPQ to regulate AR-V7 expression. **(A)** Overlap of SPOP mass spectrometry (Mass Spec) binding screen (37), AR-V7 CRISPR screen (38), and transcription regulatory binding proteins Gene Ontology (GO:0000976) identifying SFPQ as a likely mediator of SPOP-driven *AR* alternative splicing. **(B)** Correlation of *SFPQ* expression with *AR-V7* in the PCF/SU2C cohort. **(C–D)** Western blot and RT-qPCR analysis of 22Rv1 cells electroporated with SFPQ siRNA or siControl for 24hrs (RT-qPCR) and 48hrs (WB analysis). **(E-F)** Western blot and RT-qPCR analysis of 22Rv1 cells electroporated with SFPQ overexpressing plasmid versus plasmid vector control for 24hrs (RT-qPCR) and 48hrs (WB analysis). **(G-H)** SPOP expression analysis in 22Rv1 cells electroporated with siRNA against SFPQ versus siControl (G) or SFPQ overexpressing plasmid versus control plasmid vector for 24hrs (RT-qPCR) and 48hrs (WB analysis). Statistical analysis by unpaired t-test. Boxes represent quartiles, error bars represent SEM, and points represent individual biological replicates. p-values <0.05 (*), <0.01 (**), <0.001 (***), and <0.0001 (****) were considered significant.

We next sought to determine whether SPOP binds and regulates SFPQ. SFPQ contains a weak SPOP binding motif located in the GPQ rich domain, and AlphaFold modeling showed a potential interaction with SPOP MATH domain (**Fig. 5A**). We expressed myc-tagged SPOP and flag-tagged SFPQ in HEK-293T cells and performed immunoprecipitation (IP) with anti-myc and anti-flag antibodies (**Fig. 5B**). SFPQ pulled down SPOP and, reciprocally, SPOP pulled down SFPQ. Similarly, SFPQ and SPOP co-immunoprecipitated in extracted 22Rv1 and LNCaP95 PCa cell lysates (**Fig. 5C**). Importantly, SPOP inhibition disrupts the interaction between SPOP and SFPQ as shown with decreased SPOP upon SFPQ immunoprecipitation (**Fig. 5D**). To confirm that SPOP interacts with SFPQ via the weak SBC motif PASSS, we generated a truncated SFPQ mutant and showed that it binds to full-length SPOP as well as SPOP-MATH domain (**Fig. 5E**). This interaction implies a novel role of SPOP in the regulation of SFPQ in prostate cancer.

**Fig 5.**
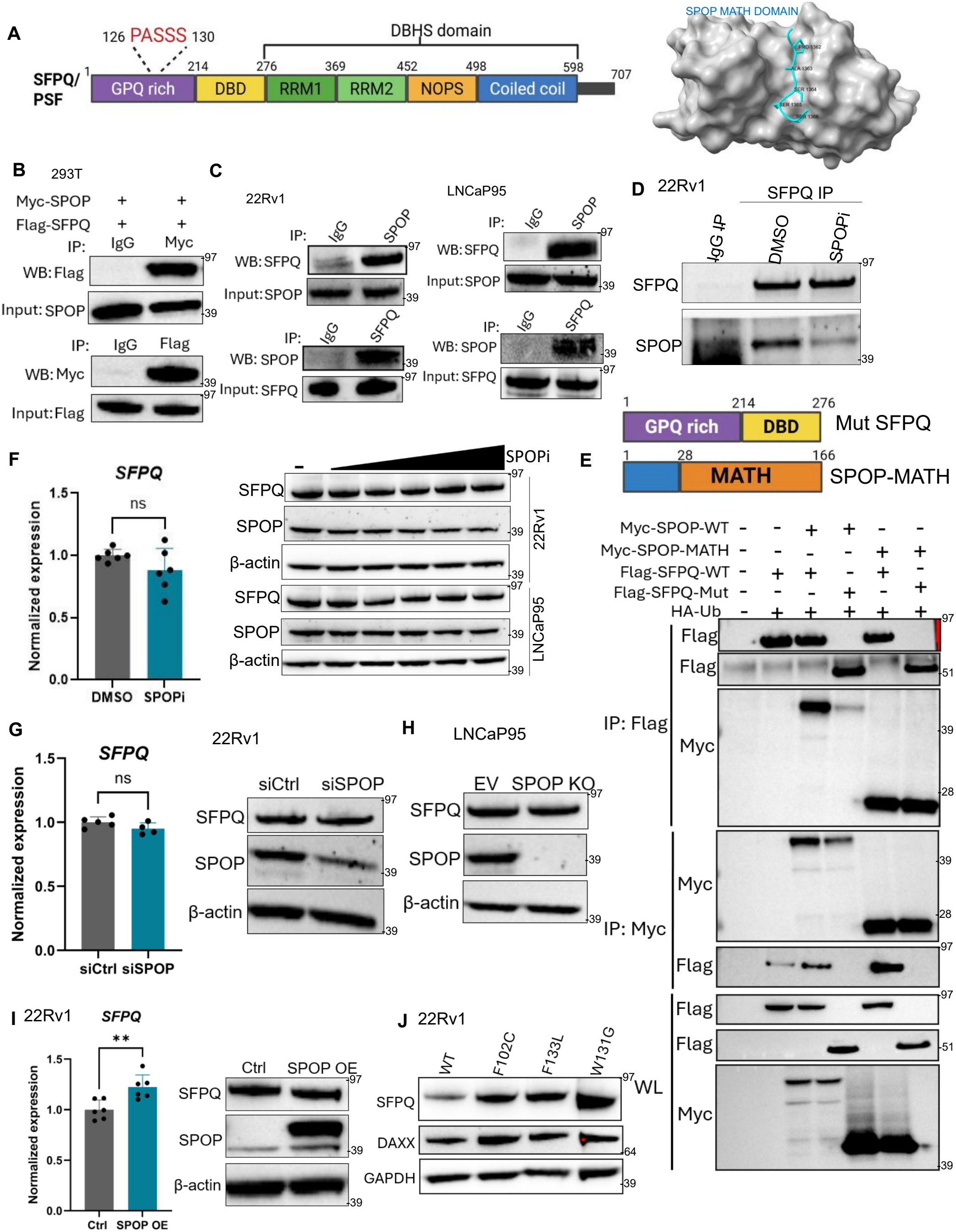
SFPQ is ubiquitinated in a SPOP-dependent manner. **(A-C)** Schematic of SFPQ showing the atypical SPOP SBC motif. **(B-C)** Co-immunoprecipitation confirming SPOP–SFPQ binding in HEK-293T transfected with Flag-SFPQ, Myc-SPOP and His-ubiquitin for 48hrs using lipofectamine 3000; 22Rv1and LNCaP95 cells. **(D)** 22Rv1 cells were treated with 15uM of SPOPi for 48hrs with addition of 20 µM of MG132 for 3hrs before harvesting the lysates in RIPA IP buffer containing protease and phosphatase inhibitor and followed by CO-IP. **(E)** HEK-293T cells were transfected with indicated plasmids for 48hrs and treated with 20 µM of MG132 for 6hrs before lysates collection. This was followed by IP with anti-flag or anti-myc antibodies per the protocol and WB analysis for the indicated proteins. **(F)** RT-qPCR of 22Rv1 of *SFPQ* transcripts in 22Rv1 treated with 20 µM of SPOPi versus DMSO for 24hrs (left); and WB analysis of 22Rv1 and LNCaP95 cells treatment with increasing concentrations of SPOPi (DMSO, 2.5 µM, 5 µM, 10 µM, 15 µM, and 20 µM). **(G)** Western blot and RT-qPCR analysis of 22Rv1 cells electroporated with SPOP siRNA or siControl for 24hrs (RT-qPCR) and 48hrs (WB analysis). **(H)** Western blot analysis of SFPQ expression in LNCaP95 with SPOP knock out in comparison to the empty vector (EV) control. **(I)** SFPQ expression analysis in SPOP overexpressing plasmid versus control plasmid vector for 24hrs (RT-qPCR) and 48hrs (WB analysis) in 22Rv1 cells. **(J)** Western blot analysis of SFPQ expression in 22Rv1 cells treated with wild type *SPOP* or *SPOP* mutants for 48hrs before lysates collection. Statistical analysis by unpaired t-test. Boxes represent quartiles, error bars represent SEM, and points represent individual biological replicates. p-values <0.05 (*), and <0.01 (**) were considered significant.

SPOP inhibition did not significantly change the mRNA or protein levels of SFPQ in either 22Rv1 or LNCaP95 cells (**Fig. 5F**). Additionally, SPOP knockdown did not change SFPQ expression in 22Rv1, and SPOP knockout did not change SFPQ expression in LNCaP95 (**Fig. 5G, H**). However, overexpression of SPOP in both 22Rv1 and LNCaP95 increased SFPQ transcripts with minimal change in protein expression (**Fig. 5I, Supplementary Fig. S6A and S6B**). Intriguingly, 22Rv1 cells transfected with SPOP mutants showed increased SFPQ expression at the protein level, implying a negative regulation of SFPQ expression by SPOP (**Fig. 5J**). Overall, these data show that SPOP interacts with SFPQ to regulate the expression of AR-V7.

### SFPQ is ubiquitinated in a SPOP-dependent manner

SPOP commonly recognizes substrates and mediates ubiquitination by the Cullin (CUL)-RING E3 ubiquitin ligase complex [12]. SFPQ has known ubiquitination sites, including in its RNA-binding and NONO-binding motifs. To determine whether SPOP functions as an E3 ubiquitin ligase adaptor for SFPQ, we transfected 293T cells with increasing concentration of SPOP and measured SFPQ expression with or without proteasomal degradation inhibitor MG132. Increasing SPOP levels slightly reduced SFPQ protein abundance. This effect was reversed by treatment with the proteasome inhibitor MG132 (**Fig. 6A**). Co-IP of SFPQ showed increased SFPQ ubiquitination in the absence of MG132 and heavily ubiquitinated SFPQ in the presence of MG132, that did not change noticeably with increasing SPOP concentration (**Fig. 6B**). To further investigate SFPQ protein turnover, we treated cells with cycloheximide (CHX) to block new protein synthesis and observed that SFPQ stability was maintained over 8 hours. Addition of SPOP inhibitor did not change SFPQ expression; however, SPOP itself was slightly reduced over time in CHX treated samples (**Fig. 6C**). Collectively, these findings suggest that SPOP can promote SFPQ ubiquitination and subsequent proteasomal degradation, despite the absence of an appreciable increase in SFPQ protein levels following SPOP knockdown or knockout in our earlier experiments.

**Fig 6.**
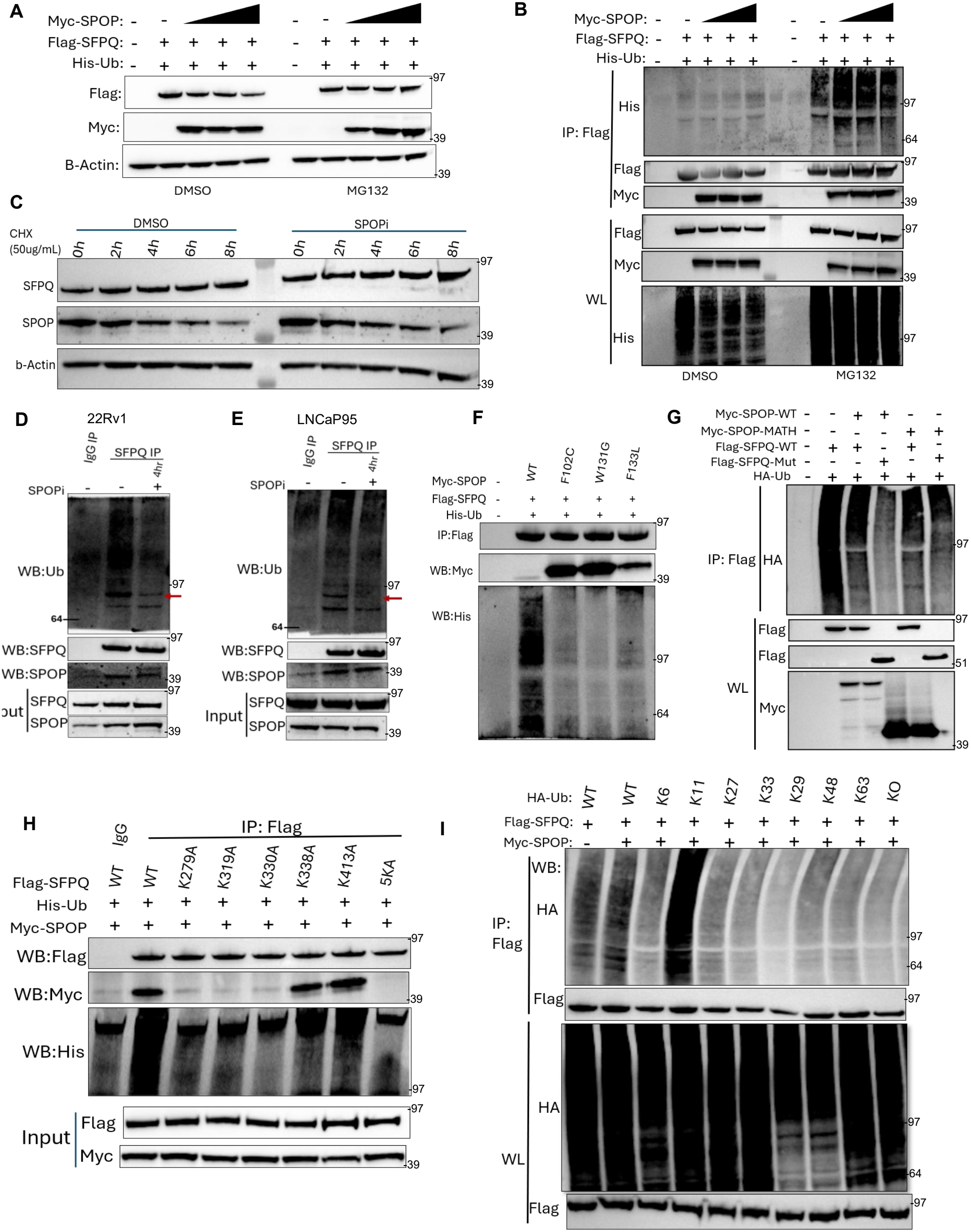
SPOP mediates SFPQ ubiquitination at multiple lysines via K11-linked ubiquitination. **(A-B):** HEK-293T cells were transfected with flag-SFPQ, His-ubiquitin or myc-SPOP at a concentration of 0mg, 1mg, 2mg or 4mg for 48hrs followed by treatment with 20 µM of MG132 for 6hrs before harvesting for WB analysis and IP. **(C)** 22Rv1 cells were plated overnight and treated with 50µg/mL of cycloheximide for the indicated time with and without 15 µM of SPOPi before lysate collection and WB analysis. **(D-E)** 22Rv1 and LNCaP95 were treated with 15 µM of SPOPi for 4hrs with addition of 20 µM of MG132 for 3hrs before harvesting the lysates in RIPA IP buffer containing protease and phosphatase inhibitor and followed by SFPQ IP with IgG as the control, and WB analysis. **(F-G)** HEK-293T cells were transfected with flag-SFPQ or mutated-SFPQ, His-ubiquitin (or HA-ubiquitin in G) or myc-SPOP WT or mutants or Myc-MATH as indicated in the figure for 48hrs followed by treatment with 20 µM of MG132 for 6hrs before harvesting for IP and WB analysis. **(H)** HEK-293T cells were transfected with myc-SPOP, His-ubiquitin or flag-SFPQ WT or mutants containing alanine as indicated in the figure for 48hrs followed by treatment with 20 µM of MG132 for 6hrs before harvesting for IP and WB analysis. **(I)** HEK-293T cells were transfected with myc-SPOP, flag-SFPQ, HA-ubiquitin WT or HA-tagged ubiquitin with single lysines that can mediate ubiquitination or a null-lysine ubiquitin for 48hrs followed by treatment with 20 µM of MG132 for 6hrs before harvesting for IP and WB analysis.

We next sought to determine whether SPOP inhibition reduces SFPQ ubiquitination. To this end, 22Rv1 and LNCaP95 cells were treated with DMSO control or 15 µM SPOPi for 4 hours with MG132, followed by SFPQ immunoprecipitation to assess its ubiquitination status. In the presence of proteasome inhibitor, treatment with SPOPi reduced SFPQ ubiquitination (**Fig. 6D-E**). Similarly, transfection of 293T cells with PCa-associated *SPOP* MATH domain mutant constructs showed complete reduction in the ubiquitination of the flag-tagged SFPQ despite retaining SFPQ binding (**Fig. 6F**). In line with the above observations, we wondered whether ubiquitination sites in or near the RNA-binding motifs of SFPQ may be targets of ubiquitination via SPOP. We performed lysine scanning using Phosphosite and identified K279, K319, K330, K338, and K413 in the RRM1 and RRM2 domains as predicted sites of ubiquitination. We observed that the truncated SFPQ that lacked these lysines was not ubiquitinated in a SPOP-dependent manner (**Fig. 6G**). We then mutated the identified lysines into alanines and performed immunoprecipitation. Notably, mutations of any of these lysines led to decreased ubiquitination of SFPQ, with the greatest reduction observed with the K330A mutant (**Fig. 6H**).

The above observations led us to conclude that these lysines are targets of SPOP-mediated ubiquitination. To determine the fate of SPOP-mediated SFPQ ubiquitination, we employed ubiquitin mutants in which all but one lysine residue were substituted with arginine, thereby restricting polyubiquitin chain formation to a specific lysine linkage. We observed that ubiquitin lysine at K11 was preferentially used for SFPQ polyubiquitination, with weak ubiquitination signals at K48 and K63 (**Fig. 6I**). K11-linked ubiquitination can promote degradation, but it can also stabilize a protein or regulate signaling and trafficking [43–45]. Notably, SPOP has been shown to mediate both degradative and non-degradative ubiquitination of target proteins in prostate cancer [38, 46]. These data further support the hypothesis that SPOP mediates the addition of K11-linked ubiquitin residues at multiple lysines in SFPQ to regulate its stability and function in the splicing activity of AR in prostate cancer.

### SFPQ ubiquitination changes its cellular localization

SFPQ associates with other spliceosome components to form RNA processing hubs that form paraspeckles and mainly localize in the interchromatin space of the nucleoplasm [23, 47, 48]. Under stressful cellular conditions such as the inhibition of transcription, paraspeckles disassemble and paraspeckle-associated proteins re-localize to crescent-shaped perinucleolar caps at the periphery of the nucleus [48]. Thus, SFPQ-mediated spliceosome changes require nuclear localization. We sought to determine whether SPOP-mediated ubiquitination of SFPQ alters its nuclear localization. We treated 22Rv1 cells with SPOPi or control for 24hrs and extracted cytosolic versus nuclear soluble and nuclear insoluble components. SFPQ was predominantly in the nuclear soluble components (**Fig. 7A-B**). SFPQ levels increased in the cytoplasm extract on SPOPi treatment, with complete depletion in the nuclear insoluble extract compared to vehicle control (**Fig. 7A**). Similarly. SPOP Knockout LNCaP95 had slightly more SFPQ in the cytoplasmic extract compared to empty vehicle control (**Fig. 7B**). To further confirm our findings, we used confocal microscopy to visualize the localization of SFPQ. In SPOPi treated group, SFPQ showed peripheral nuclear membrane accumulation compared to control and less colocalization with DAPI (**Fig. 7B-D**). Overall, these data show that SPOP is critical for SFPQ ubiquitination and its nuclear localization within the nucleus interior rather than at the nuclear periphery, potentially facilitating the alternative splicing of *AR*.

**Fig 7.**
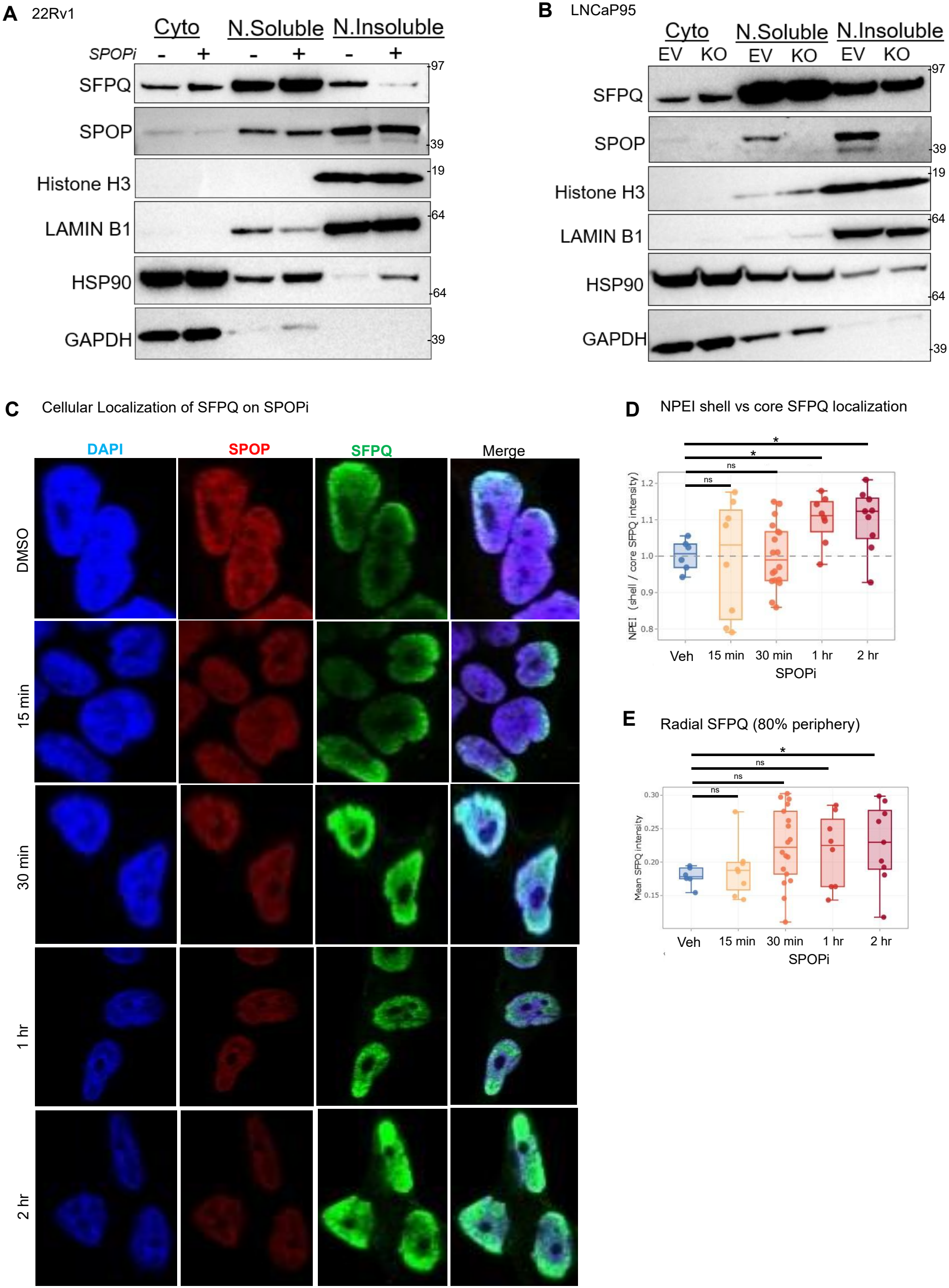
SFPQ ubiquitination changes its cellular localization. **(A-B)** 22Rv1 cells were treated with 15 µM of SPOPi versus DMSO control for 24hrs before harvesting and nuclear extraction as per the protocol; in B, LNCaP95 cells (EV vs. SPOP KO) were grown in culture before harvesting for nuclear extract and WB analysis for SFPQ expression. **(C-E)** 22Rv1 cells were treated with 15 µM of SPOPi for the indicated timepoints before fixation with 4% PFA, permeabilization, and staining with anti-mouse AF488 and anti-rabbit AF546 and DAPI stain. The slides were mounted with Prolong Gold (Invitrogen) and imaged with 60X 1.4NA oil objectiveson an Applied Precision DeltaVision Ultra microscope (Cytiva). A blinded image analysis algorithm was used to measure NPEI shell versus core SFPQ localization, as well as radial SFPQ localization, for each image.

Taken together, our data show that SPOP facilitates the addition of K11-linked ubiquitin residues at multiple lysines in SFPQ. Upon SPOP inhibition, SFPQ ubiquitination is lost resulting in perinuclear localization and altered alternative splicing of *AR*, suppressing *AR-V7* production.

## DISCUSSION

In the present study, we identify a context-dependent role for wild-type SPOP: in ARPI-resistant APMR PCa, SPOP contributes to ARPI resistance through ubiquitination of SFPQ that drives alternative splicing of *AR* to produce splice variant *AR-*V7. AR-V7, which lacks the ligand binding domain, translocates to the nucleus to drive androgen-independent, ARPI-insensitive PCa growth. These findings nominate the SPOP–SFPQ– AR-V7 axis as a druggable driver of ARPI resistance in the 85-94% of PCa with intact SPOP function.

While SPOP is widely viewed as a tumor suppressor in APMN/S PCa and loss-of-function *SPOP* mutations drive tumorigenesis in up to 15% of PCa cases, our findings posit SPOP in ARPI-resistant APMR PCa as a paradoxical oncogene. This activity fits other clinical contexts; for example, *SPOP* is a proto-oncogene in endometrial cancer, where gain-of-function mutations drive cell growth and division [19, 20]. Clinically, *SPOP*-mutant prostate cancers are unusually sensitive to ARPI therapies, a phenomenon not fully explained by classical models focused on AR-FL turnover and androgen biosynthesis. Our work helps reconcile this paradox: in the ARPI-resistant state, wild-type SPOP appears to drive androgen-independent *AR* splice variants through regulation of spliceosome machinery, particularly SFPQ. Thus, despite its suppressive effect on AR-FL, SPOP may exert oncogenic effects by promoting AR-V7-mediated androgen-independent signaling, thereby facilitating resistance to LBD-directed ARPI therapy. This context dependence aligns with reports that SPOP can exhibit oncogenic functions in endometrial cancer, underscoring that SPOP biology is highly pathway- and lineage-specific.

While *SPOP* mutations comprise only 6-15% of PCa cases, our findings propose a method to extend this weakness to the other 85-94% of patients with *SPOP-*wild type PCa. Functionally, we found that SPOP inhibition alone reduced viability in ARPI-resistant cells and markedly synergized with enzalutamide in our models. A plausible explanation is two-pronged: SPOPi decreases AR-V7 (removing the dominant resistance driver) and may increase the relative importance of AR-FL signaling, thereby sensitizing tumors to LBD-directed ARPIs. Clinically, this suggests a combination strategy in *SPOP* wild-type, AR-V7-high APMR to reverse resistance and potentially as an earlier line to delay the emergence of AR-V7-mediated resistance. Although the inhibition of a tumor suppressor like SPOP is unorthodox, our results suggest that this paradoxical approach may induce ARPI sensitivity in *SPOP* wild-type APMR. Biomarkers that could direct this care include *SPOP* status (*i.e.*, wild-type) and AR-V7 expression.

Several alternative mechanisms could contribute to the observed increased ARPI sensitivity on SPOP inhibition. First, SPOP has many substrates; changes in AR-V7 might reflect combined effects across splicing regulators beyond SFPQ (*e.g.*, NUDT21). Second, the small molecule compound SPOP-IN-6b blocks MATH domain recognition broadly; although our genetic data echo the pharmacology, additional off-target effects may contribute to these observations. Further, the present study was limited to cellular models and there is as yet no clinically available SPOP inhibitor.

Our observations show that SPOP functions as a context-dependent oncogenic driver in PCa through a new mechanism, revealing a potential therapeutic opportunity to target SPOP in advanced prostate cancer. We propose an updated view of SPOP in prostate cancer as both a tumor suppressor with respect to AR-FL abundance and as a context-dependent oncogenic driver of AR-V7-mediated ARPI resistance through spliceosome regulation. Inhibiting SPOP reverses this resistant state and restores ARPI sensitivity in AR-V7-driven models, providing a novel potential therapeutic strategy. If successful, this could open a path to extend ARPI control to patients with *SPOP* wild-type, AR-V7-positive PCa

## MATERIALS AND METHODS

### Public datasets and transcriptomic analysis

We analyzed publicly available transcriptomic and clinical data from TCGA uterine corpus endometrial carcinoma (UCEC), TCGA prostate adenocarcinoma (PRAD), the 2019 PCF/SU2C advanced prostate cancer cohort, and the localized and metastatic prostate cancer cohort reported by Taylor et al (PMID 20579941, GSE21032). Tumor identifiers linked expression data with mutational annotations, clinical characteristics, and outcomes.

We derived a transcriptional signature from TCGA UCEC [34]. A tumor was assigned to the SPOP GOF gain-of-function if it carried a missense SPOP mutation at one of the curated recurrent residues used in the analysis: 45, 46, 47, 50, 78, 79, 80, 99, 103, 104, 116, 117, 121, 131, 138, or 140. UCEC tumors without one of these curated missense events were analyzed as non-GOF comparators. For each gene in the TCGA UCEC mRNA z-score matrix, differential expression was modeled using limma with empirical Bayes moderation stratified by UCEC subtype. The SPOP gain-of-function coefficient from this subtype-adjusted model was used as the activation estimate. Genes with positive logFC were considered activated in SPOP GOF UCEC, and nominal and FDR-adjusted P values were retained for reporting. Candidate genes were restricted to positive limma logFC genes present in both TCGA PRAD and SU2C 2019 expression matrices, then ranked by descending limma logFC with P value as a secondary ordering variable. The SPOP signature was defined as the first 200 genes in this ranked list (**Supplementary Table 1**). For each prostate cancer sample, the SPOP signature score was calculated as the mean expression z-score across the member genes. The same gene set and scoring rule were used for each dataset. Median SPOP score in each dataset was selected as the pre-specified cutoff for analysis. Bootstrapping was performed with subsets as well as SPOP score tertiles, which both produced similar outcomes. Survival was estimated with the Kaplan-Meier method and hazard ratios were calculated with Cox proportional hazards models. We assessed associations between signature scores and ARV7 expression of PCF/SU2C, including analyses stratified by prior ARPI exposure. We calculated a spliceosome expression score as the mean z-score expression of genes in the KEGG spliceosome gene set obtained from MSigDB.

### Cell lines and cell culture

C4-2, LNCaP, VCaP, 22Rv1, and HEK-293T cell lines were purchased from ATCC. LNCaP95 cells were generously provided by the laboratory of Dr. Jun Luo at Johns Hopkins University and cultured in phenol red free RPMI 1640 containing 10% charcoal-stripped fetal bovine serum (FBS), and 1% antibiotic/antimycotic. C4-2, LNCaP, VCaP, and 22Rv1 cells were maintained at 37 °C and 5% CO^2^ in RPMI 1640 containing 10% fetal bovine serum (FBS), 1% antibiotic/antimycotic, and 2% HEPES buffer (Thermo Fisher Scientific). HEK-293T cells were maintained in DMEM medium with 10% FBS, 1% antibiotic/antimycotic, and 2% HEPES buffer. Mycoplasma contamination was tested for regularly using the PCR Mycoplasma Detection Set (Lonza, #LT07-218). All cell lines are negative for mycoplasma contamination.

### Cell survival analysis

For cell survival analysis, cells were seeded in 96-well (2k-5k cells/well, depending on cell line) or 6-well (200k-300k cells/well) plates and cultured in growth media as specified above. On the next day, the cells were treated with indicated drugs for 5 days. Cells were then fixed and stained with sulforhodamine B (SRB) (Thermo Scientific # AAA1476906). Cells were washed multiple times in 1% acetic acid water and left out to dry. The SRB was solubilized in 10mM unbuffered Tris base (pH 10.5) and briefly shook on a plate shaker before reading fluorescence at excitation Blue-475nm and emission at 560-640nm on a BioTek plate reader gen 5. Survival was calculated as: Survival (% vehicle) =(sample well/average of vehicle wells)*100.

### Incucyte apoptosis assay

Cells expressing Nuclight Red (Sartorius, # BA-04902) were seeded in 96-well plates at a density of 5,000 cells per well and treated 24 h later with DMSO or the indicated drugs plus a 1:2000 dilution of Caspase3/7-Green (Sartorius, #4440). Cells were imaged every 4 hours for 2 days in an IncuCyte S3 instrument and the simple ratio of apoptotic cells (green) to total cells (red) was determined.

### BrdU proliferation assay

Cells were plated in technical triplicate in 96 well format at the densities described in the Cell viability section. After 24 hours post plating, cells were treated with either vehicle or SPOPi or Enz or combination of SPOPi and Enz. On the same day of drug treatment, Stock Brdu (Sigma Aldrich # QIA58 BrdU Cell Proliferation Assay) was diluted 1:2000 in complete media and added to 20uL of drug treated media. Cells were incubated with BrdU at 37°C for 24hours to allow for DNA synthesis-based incorporation. The remainder of protocol was carried out as described in Sigma Aldrich protocol, with the lot specific 1:1000 dilution of secondary antibody. Dual wavelength of 450-540nm absorbance values derived from ELISA were measured using the BioTek plate reader gen 5. The triplicate measurements per condition were imported to Graphpad prism and the data background subtracted, normalized to vehicle treated controls to generate the normalized proliferation.

### RNA isolation and Real-time PCR (qRT-PCR) analysis

Total RNA was isolated from cells using Direct-Zol RNA MiniPrep Kit (Zymo Research # R2051) as per the manufacturer’s protocol. A NanoDrop 2000 spectrophotometer (Thermo Fisher Scientific) was used to assess RNA yield and quality. cDNA was generated from 1mg of RNA using the ZymoScript RT Premix Kit (Zymo Research #R3012). Amplification was performed in a QuantStudio 3 Real-Time PCR system (Appplied Biosystems) using PowerUP SYBR Green Mix (Applied Biosystems # A25742). Relative mRNA expression was calculated and normalized to the expression of the house-keeping gene β-actin *(ACTB).* Primer sequences used for qPCR are listed in Supplementary Data.

### RNA sequencing analysis

For RNA sequencing (RNAseq), libraries were prepared by the Mayo Clinic NGS Core using Illumina TruSeq RNA prep kit and standard protocol. The RNA libraries were sequenced as 51 nt pair-end reads at one sample per lane of an Illumina HiSeq 2500, generating an average of 265 million reads per sample. All reads were aligned to the human reference genome (GRCh37/hg19) by TopHat 2.0.9 using default options. Gene expression counts were generated using RSeQC and expression differential analysis was conducted using *R!* package DESeq (version 3.6.8). GSEA was carried out using the signature scores per gene (fold change) in pre-ranked mode with default settings. GO analysis was performed using *R!* package gProfiler.

### Western blotting, Co-immunoprecipitation, and Cycloheximide (CHX) treatment

Cells were harvested and lysed in RIPA IP lysis buffer (ThermoFisher # 87788) or RIPA buffer (ThermoFisher # 89900) with 1% protease and phosphatase inhibitor cocktails and rotated at 4°C for 1hr or sonicated. Cell lysate was centrifuged for 10 minutes at 13,000xg at 4°C and protein quantified with BCA kit (ThermoFisher # P123227). For Co-IP, 600mg of protein lysate was incubated with magnetic beads (protein A/G magnetic beads, Invitrogen #88803)/antibody conjugate for 3hrs or overnight at 4°C. This was followed with 3 washes in RIPA IP wash buffer containing NaF, DTT, PMSF, and 0.05% Triton. Samples were eluted with LDS, boiled for 5 minutes at 95°C, followed by western blotting. Primary antibodies incubation was done overnight at 4°C, followed by 3 washes in 5% milk TBST and 1hr incubation at room temperature with secondary HRP conjugated antibodies. After washes, membranes were incubated with SuperSignal West Pico PLUS Chemiluminescent Substrate (ThermoFisher, # P134580) for 5 mins and imaged on iBright 1500. Antibody information is provided in the Supplementary Data.

### Electroporation and Transfection

For siRNA-mediated knockdown, cells were transfected with siRNA control or siRNA against SPOP or SFPQ using the Neon Transfection System (Invitrogen) following the manufacturer’s protocol (siRNAs are listed in the Supplemental Table 4). Gene knockdown efficiency was assessed by qRT-PCR at 24 hours and Western blotting at 48 hours after transfection.

For plasmid transfection, 2mg of HA-ubiquitin (or other constructs), Flag-SFPQ or Myc-SPOP DNA was transfected into the cells (293T or other cells as specified) using the Neon Transfection System as described above or using Lipofectamine 3000 (Invitrogen) per manufacturer’s protocol. Downstream analysis and transfection efficiency was assessed at 24 or 48 hours as specified in each experiment.

### Plasmids and Site-directed Mutagenesis

Plasmids used in this work are described in Supplementary Table 2. For FLAG-SFPQ plasmids pJ003-pJ008, potential ubiquitination sites, lysine residues were mutated to alanine residues using site-directed mutagenesis following manufacturer’s protocol (Agilent #200523). SPOP and SFPQ gene truncations were created using PCR amplification of vector backbones and desired truncations followed by standard Gibson cloning (NEB # E5510S). Generated plasmid sequence was verified by whole plasmid sequencing. Oligonucleotides used for site-directed mutagenesis and PCR amplification are listed in Supplementary Table 3.

### In vivo ubiquitination assays I

For in vivo ubiquitination, HEK-293T cells (or otherwise specified) were transfected with plasmids for HA-Ub (Or HA-Ub mutants or His-Ub) purchased from Addgene (supplemental table 2), Flag-SFPQ (or Flag-SFPQ mutants), Myc-SPOP, and other indicated constructs. After 42hrs, cells were treated with 20μM of MG132 for 6hrs or 10μM of MG132 for 6hrs or DMSO control. Following MG132, cells were then harvested and lysed with RIPA IP lysis buffer plus 1x protease and phosphatase inhibitor cocktail. The lysate was subjected to co-immunoprecipitation using anti-Flag-conjugated protein A/G magnetic beads (Invitrogen # 88803) or Flag primary antibody plus protein A/G beads as described in co-IP assay. Western Blot analysis was performed on IP lysates using anti-HA primary antibodies.

### In vivo ubiquitination assays II

HEK-293T cells (or otherwise specified) were transfected with plasmids for HA-Ub (Or HA-Ub mutants or His-Ub) purchased from Addgene (supplemental table 2), Flag-SFPQ (or Flag-SFPQ mutants), Myc-SPOP, and other indicated constructs. After 42hrs, cells were treated with 20μM of MG132 for 6hrs or DMSO control. Following MG132, cells were then harvested and lysed with RIPA IP lysis buffer plus 1x protease and phosphatase inhibitor cocktail and 1% SDS. The lysates were boiled for 10 minutes. 1mg of lysate was used for co-immunoprecipitation using anti-Flag-conjugated protein A/G magnetic beads (Invitrogen # 88803) or Flag primary antibody plus protein A/G beads as described in co-IP assay. Western Blot analysis was performed on IP lysates using anti-HA primary antibodies.

### Nuclear extraction

Nuclear extraction was conducted using a Nuclear Extract Kit (Abcam #ab219177) per manufacturer’s instructions. Briefly, cells were treated with 15μM of SPOPi for 24hrs or 48hrs with DMSO as the control. Cells were then washed twice in PBS and scraped into a 15ml-conical. Cells were then pelleted and resuspended in cytoplasmic extraction buffer with 1x protease inhibitor and 1X DTT. The lysate was incubated on ice for 10 minutes and spun at 1000xg for 3 mins for cytoplasmic proteins collection. The pellet was resuspended in nuclear extraction buffer with 1x protease inhibitor and 1x DTT and incubated on ice for 15 minutes with brief vortexing every 5 minutes. The lysate was then spun at 3,000xg for 3 minutes for soluble nuclear protein collection. The pellet was resuspended in nuclear lysis buffer containing 1x protease inhibitor and 1x DTT and briefly sonicated to get the nuclear insoluble proteins. Protein quantification was done on the collected lysates followed by Western Blotting.

### Immunofluorescence microscopy

22Rv1 cells were grown on glass coverslips and fixed with 4% paraformaldehyde for 30 minutes and permeabilized with 0.1% Triton for 10 minutes at room temperature. After blocking in 2.5% BSA for 1 hour, coverslips were incubated with the indicated primary antibody against SFPQ and SPOP for 2 hours at room temperature, followed by PBS washes and incubation with Alexa Fluor 488–conjugated, Alexa 647-conjugated, and Alexa 546-conjugated secondary antibodies. Cells were counterstained with DAPI prior to mounting in Prolong Gold (Thermo Fisher # P36930). Images were acquired with 60 × 1.4NA oil objectives on a Stellaris 5 confocal microscope (Leica). *Immunofluorescence quantification*: We quantified SFPQ and SPOP localization in 22Rv1 cells treated with DMSO control versus 15 μM SPOP inhibition at 15, 30, 60, and 120 minutes. by analyzing 8-bit fluorescence image exports, using DAPI, Alexa Fluor 546, and Alexa Fluor 488 channels to identify nuclei, SPOP, and SFPQ, respectively. We measured NPEI shell versus core SFPQ localization, as well as radial SFPQ localization, for each image.

### CRISPR gene editing

SPOP knockout (KO) PCa cell lines were generated via CRISPR-Cas9. Guide RNA (gRNA) sequences were selected using the BROAD Institute’s CRISPick software (RRID:SCR_025148) and synthesized (Integrated DNA Technologies). Individual gRNAs were cloned into the PX458 plasmid (Addgene #48138) under a U6 promoter with 2A-EGFP and ampicillin-resistance expression via BbsI-HF restriction digest (New England Biolabs). Final plasmids were sequence validated (Genewiz). Cells were transfected in Opti-MEM medium (Gibco) using Lipofectamine 2000 reagent (ThermoFisher # L3000008). After 48 hours, cells were single cell sorted by GFP expression in the Mayo Clinic Flow Cytometry Core to ensure clonality. Sorted cells were expanded and KOs were confirmed via western blot for SPOP expression. Controls were developed from GFP-negative cells that were also sorted and clonally expanded.

gRNA Sequences:

SPOP-1F: CAC CGC AGA GAG TCA ACG GGC ATA T SPOP-1R: AAA CAT ATG CCC GTT GAC TCT CTG C

SPOP-2F: CAC CGC GGG CAT ATA GGT TTG TGC A SPOP-2R: AAA CTG CAC AAA CCT ATA TGC CCG C

SPOP-3F: CAC CGT GTC CAA AGA GTG AAG TTC SPOP-3R: AAA CGA ACT TCA CTC TTT GGA CAC

### Generation of enzalutamide-resistant C4-2 cells

C4-2 enzalutamide-resistant (EnzR) cells were generated through long-term exposure to increasing concentrations of enzalutamide. Parental C4-2 cells were cultured in RPMI-1640 medium supplemented with 10% fetal bovine serum (FBS), 2% HEPES, and 1% penicillin-streptomycin. When cultures reached approximately 70% confluence, cells were treated with 5 μM enzalutamide. Culture medium and drug were replenished every 3 days until cells reached confluence. Cells were then passaged at a 1:4 ratio and, following recovery, exposed to the next enzalutamide dose (10 μM). This stepwise dose-escalation protocol was repeated in 5 μM increments until a final concentration of 50 μM enzalutamide was achieved. Cells were cryopreserved at multiple stages throughout the selection process. Following approximately 80 passages under continuous drug selection, cells were designated as enzalutamide-resistant (EnzR).

Acquisition of resistance was confirmed by colony formation assays. As a passage-matched vehicle control, parental C4-2 cells were cultured in parallel under identical conditions and treated with equivalent concentrations of dimethyl sulfoxide (DMSO) corresponding to the vehicle used for enzalutamide administration. Control cells underwent the same medium replacement schedule, passaging regimen, and duration of culture as EnzR cells.

### Statistical Analysis

Statistical analyses were performed using *R!* Statistical Software (R Foundation) and GraphPad prism software. Unpaired student’s *t*-test assessed statistical differences in experimental groups except where otherwise indicated. Figures comprising box plots show quartile values and individual data points. Mean values and 95% confidence intervals (CI) are indicated in corresponding supplemental figures and tables. P <0.05 was considered statistically significant. In figures, p values are denoted <0.05 with *, <0.01 with **, <0.001 with ***, and <0.0001 with ****.

## Authors’ Contributions

J.K. Gicobi: Conceptualization, investigation, methodology, data analysis, writing– original draft, writing–review and editing. S.M. Gregory: Investigation, methodology, data analysis, writing–review and editing. K. van Elten: Investigation, methodology, writing–review and editing. N.A. Becker: Investigation, methodology, data analysis, writing–review and editing. J.B. Korleski: Data curation and analysis, methodology. E.A. Bering: Investigation, methodology, data analysis, writing–review and editing. P. F. Rosen: Data curation, Writing-review and editing. A.J. Tabiim: Writing–review and editing. J. G. Zarka: Data curation, writing–review and editing. A. Chakrabarty: Investigation and methodology. H. Xie: Data curation and investigation. H. Huang: Data curation and investigation. S.S. Park: Data curation, investigation, writing-review and editing. O. Sartor: Data curation and investigation. W. Tan: Funding, data curation, and investigation. G. Mer: Data curation and investigation. J. Domingo-Domenech: Data curation and investigation. V. Rodriguez-Bravo: Data curation and investigation. F. Lucien-Matteoni: Data curation and validation. S.M. Dehm: Funding, visualization, data curation, writing–review and editing. E.S. Antonarakis: Funding, visualization, data curation, writing–review and editing. E.I. Heath: Funding, writing–review and editing. D.S. Childs: Writing–review and editing. J.J. Orme: Conceptualization, data curation, formal analysis, writing–original draft, writing–review and editing, funding acquisition, and supervision.

## Acknowledgements

We thank Dr. Jun Luo (Johns Hopkins University) for providing LNCaP95 cells. We thank the Mayo Clinic Medical Genome Facility for RNA sequencing library preparation and sequencing. We thank Vicki Taylor for editorial and administrative assistance.

This work was supported by the Prostate Cancer Foundation (YIA to JKG, Challenge Award to JJO, OS), National Cancer Institute (K08CA299698 to JJO; K12CA090628 to JJO, SPORE P50CA298941 to JJO, ESA, SMDK, JDD, WT), and the Arnold and Kit Palmer Award for Cancer Research from the Mayo Clinic Comprehensive Cancer Center (JJO). Funders had no role in the study design, data collection and analysis, decision to publish, or preparation of the manuscript.

