## Supplemental Figures for "Wild-type SPOP promotes AR-V7 expression via SFPQ and is targetable with SPOP inhibition"

### SUPPLEMENTAL FIGURE AND LEGENDS

Supp. Figure 1

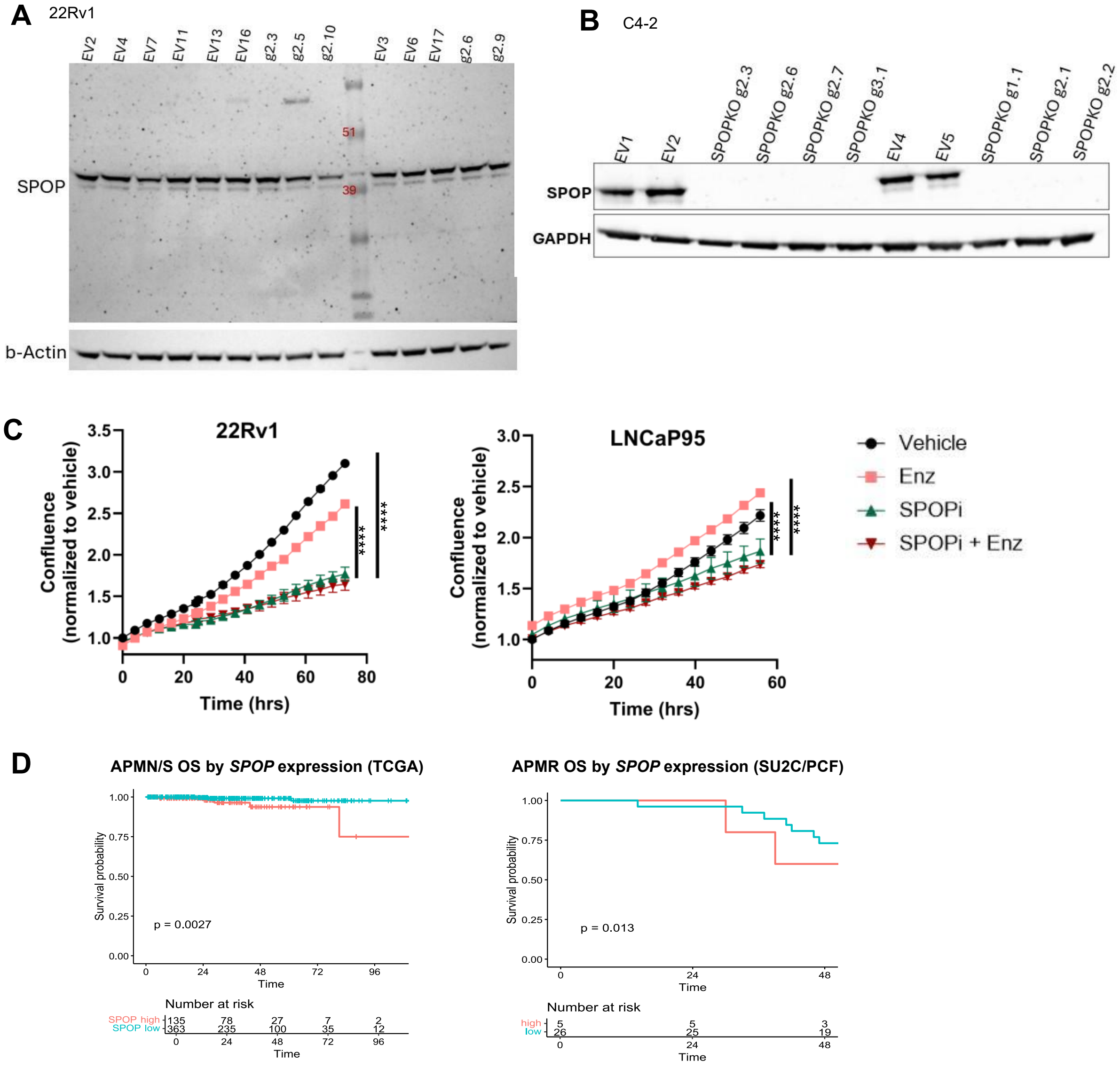



**Supplemental Figure 1. ARPI resistant prostate cancer cells are sensitive to SPOP inhibition. (A-B)** Western blot analysis for SPOP knock out versus empty vector using CRISPR in 22Rv1 (A) and C4-2 (B) cells. **(C)** 22Rv1 and LNCaP95 cells were plated overnight. Next day the cells were treated with 10 µM of SPOPi or 10 µM of Enz or combination, and in addition, NucLight (red) for nuclear staining and caspase 3/7 for apoptosis measurement. The cells were imaged by Incucyte every 4 hours for 48 hours. Confluence normalization was calculated by dividing the total number of cells to the DMSO control total number of cells. **(D)** Kaplan-Meier analyses of SPOP high versus SPOP low tumors, in TCGA PRAD hormone-sensitive prostate cancer (APMS; progression-free survival) and PCF/SU2C androgen pathway modulator resistannt (APMR; overall survival). Statistical analysis by unpaired t-test. Boxes represent quartiles, error bars represent SEM, and points represent individual biological replicates. p-values <0.05 (*), <0.01 (**), <0.001(***), and <0.0001(****) were considered significant.

### Supp. Figure 2

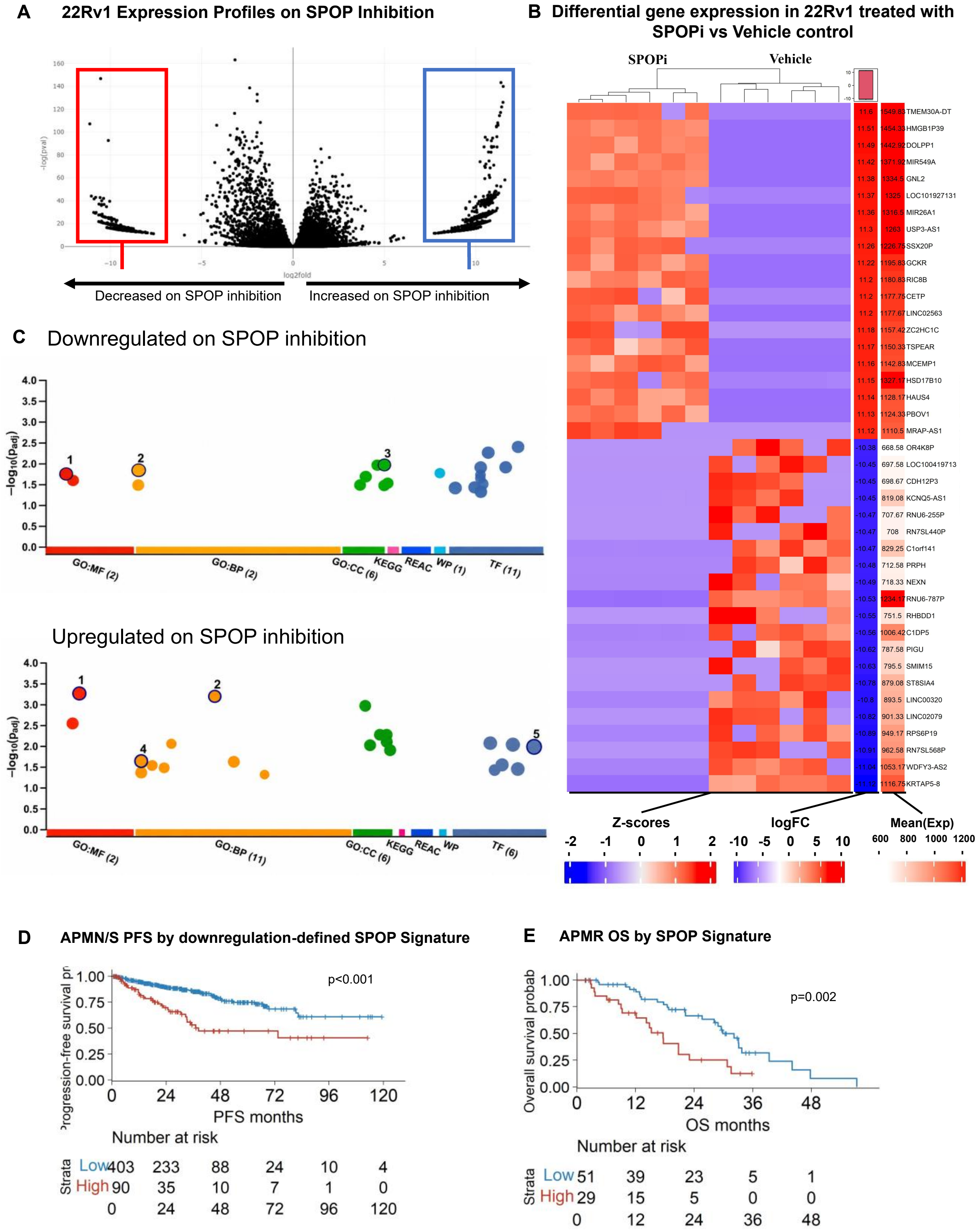

**Supplemental Figure 2. SPOP inhibition and SPOP activity alter spliceosome activity in PCa. (A)** Volcano plot showing log-adjusted expression changes on treatment with SPOP inhibitors. Decreased (left) and increased (right) gene expression is shown on the x-axis, while negative log of p value is shown on the y-axis. **(B)** Heatmap of the top upregulated and downregulated genes after SPOPi treatment in 22Rv1 cells. Z-scores of each of 6 replicates of vehicle- and SPOPi-treated biological replicates are shown as well as the mean log fold-change (logFC) and mean expression. **(C)** Gene Ontology analysis of genes downregulated and upregulated after SPOPi treatment, showing perturbation of mRNA-processing and spliceosome-associated programs. Adjusted p-values represent FDR correction. Representative genes are annotated. **(D)** Kaplan-Meier analyses of SPOP signature-high versus SPOP signature-low tumors (down-regulated genes in the SPOP score signature), split by median values, in TCGA PRAD hormone-sensitive prostate cancer (APMS; progression-free survival) and PCF/SU2C androgen pathway modulator resistannt (APMR; overall survival). SPOP signature-high status was associated with inferior PFS in TCGA PRAD (HR 2.20, 95% CI 1.43-3.41; $p=0.004$) and inferior OS in PCF/SU2C APMR (HR 2.18, 95% CI 1.18-4.00; $p=0.01$).

### Supp. Figure 3

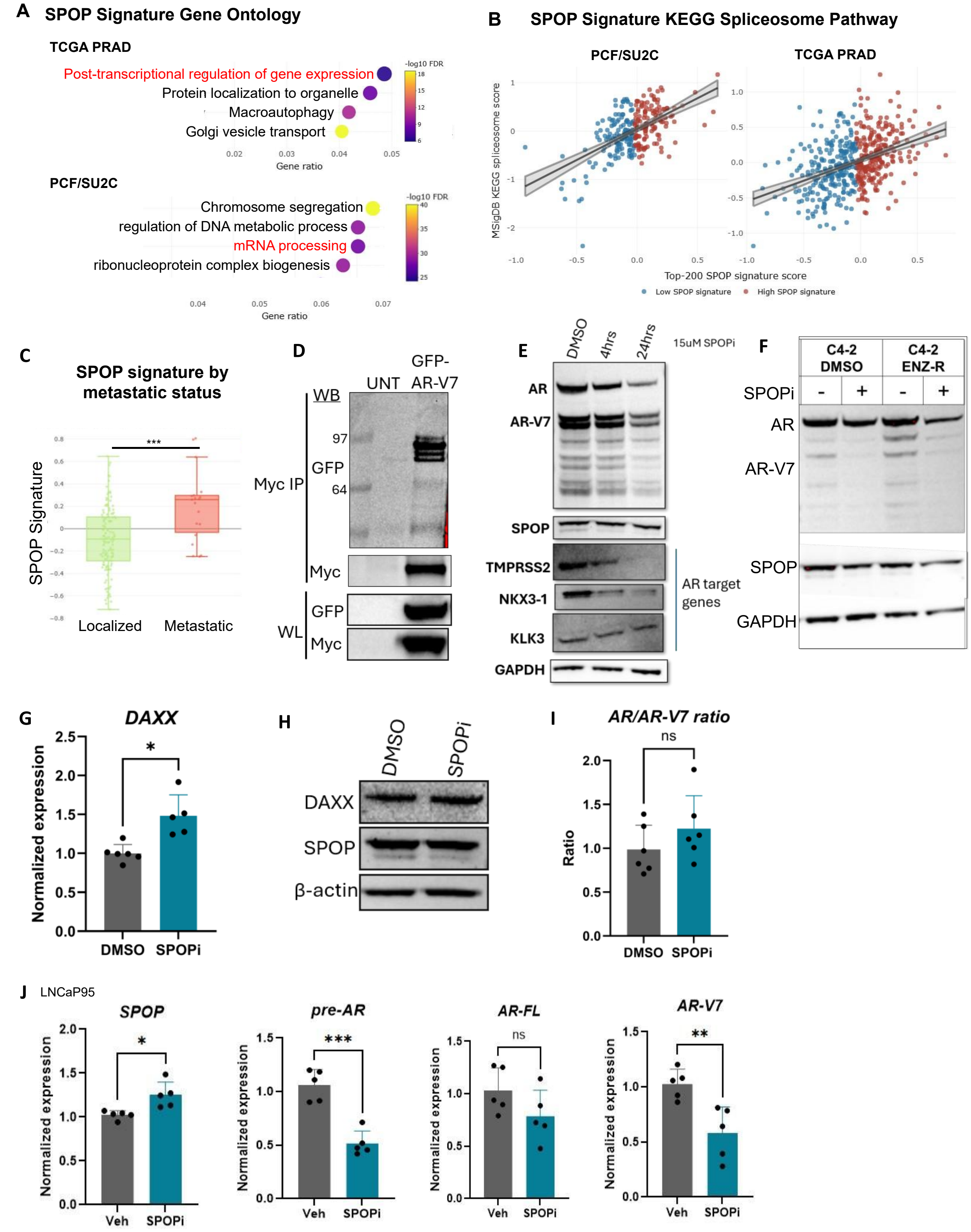

**Supplemental Figure 3. SPOP inhibition reduces AR-V7 expression. (A)** Gene Ontology analysis comparing SPOP signature-high versus SPOP signature-low tumors in TCGA PRAD and PCF/SU2C prostate cancer cohorts. Enriched terms include post-transcriptional regulation, mRNA processing, and spliceosome-related biology. **(B)** KEGG spliceosome pathway activity scores plotted against SPOP signature scores in TCGA PRAD and PCF/SU2C cohorts. SPOP signature correlated with spliceosome activity in TCGA PRAD (linear-model slope 0.585, $R^2=0.176$, $p=1.7*10^{-22}$) and PCF/SU2C APMR (slope 1.281, $R^2=0.322$, $p=4.8*10^{-24}$). **(C)** SPOP signature scores in localized versus metastatic prostate cancer samples from Taylor et al. (35), showing higher SPOP signature scores in metastatic disease (Wilcoxon $p=0.0004$). **(D)** Western blot analysis of IP in 293T cells transfected with GFP-AR-V7, Myc-SPOP for 48hrs followed by treatment with of 20 µM MG132 for 6hrs before harvesting. **(E-F)** Western blot analysis of AR target genes in 22Rv1 cells, and C4-2 ENZ-R cells treated with 15 of SPOPi versus DMSO control. **(G-H)** Western blot and RT-qPCR of DAXX in 22Rv1 cells treated with 15 of SPOPi versus DMSO control. **(I)** The ratio of AR/AR-V7 trascripts in 22Rv1 treated with 20 µM of SPOPi or control DMSO for 24hrs before harvesting and analysis. **(J)** RT-qPCR analysis of pre-AR, AR-FL, and AR-V7 expression in LNCaP95 with treated with 20 µM of SPOPi or control DMSO for 24hrs before harvesting and analysis. Statistical analysis by unpaired t-test. Boxes represent quartiles, error bars represent SEM, and points represent individual biological replicates. p-values <0.05 (*), <0.01 (**), <0.001 (***), and <0.0001 (****) were considered significant.

Supp. Figure 4

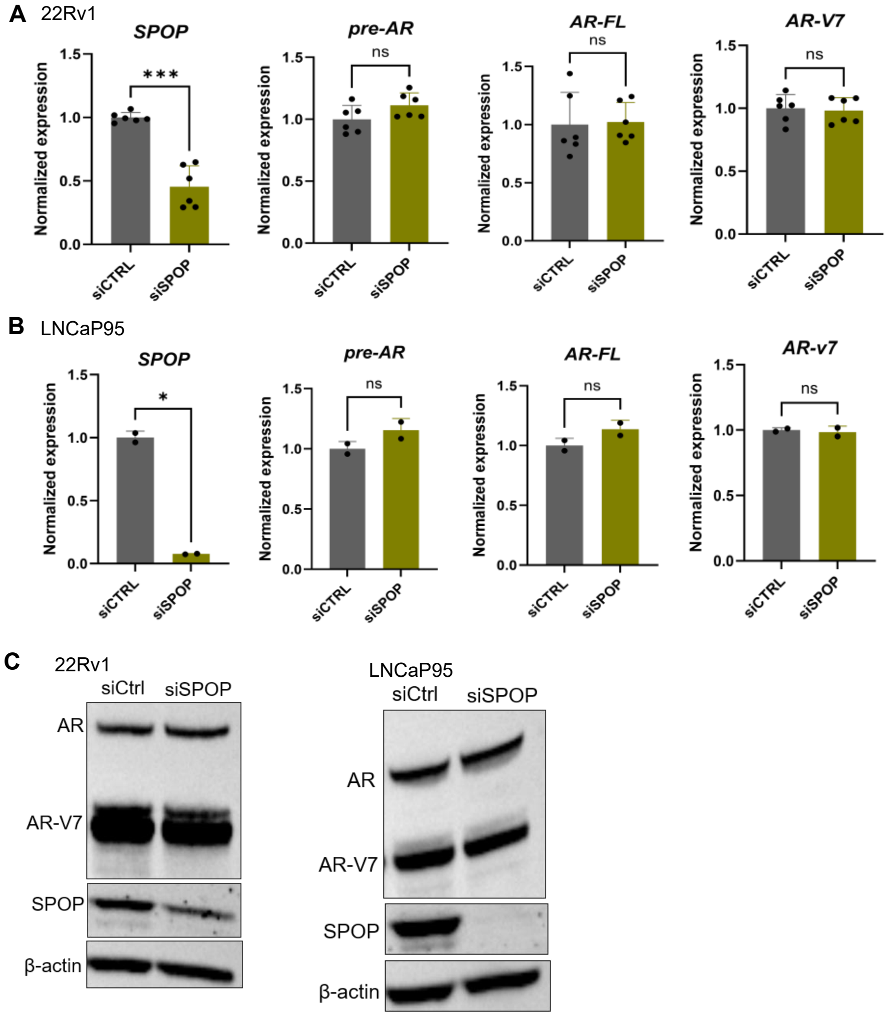



**Supplemental Figure 4. SPOP knockdown in 22Rv1 and LNCaP95 does not change AR-V7 expression. (A-C)** RT-qPCR analysis of pre-AR, AR-FL, and AR-V7 expression in 22Rv1 and LNCaP95 cells electroporated with siSPOP or sicontrol for 24hrs before harvesting and analysis. Statistical analysis by unpaired t-test. Boxes represent quartiles, error bars represent SEM, and points represent individual biological replicates. p-values <0.05 (*), <0.01 (**), <0.001 (***), and <0.0001 (****) were considered significant.

### Supp. Figure 5

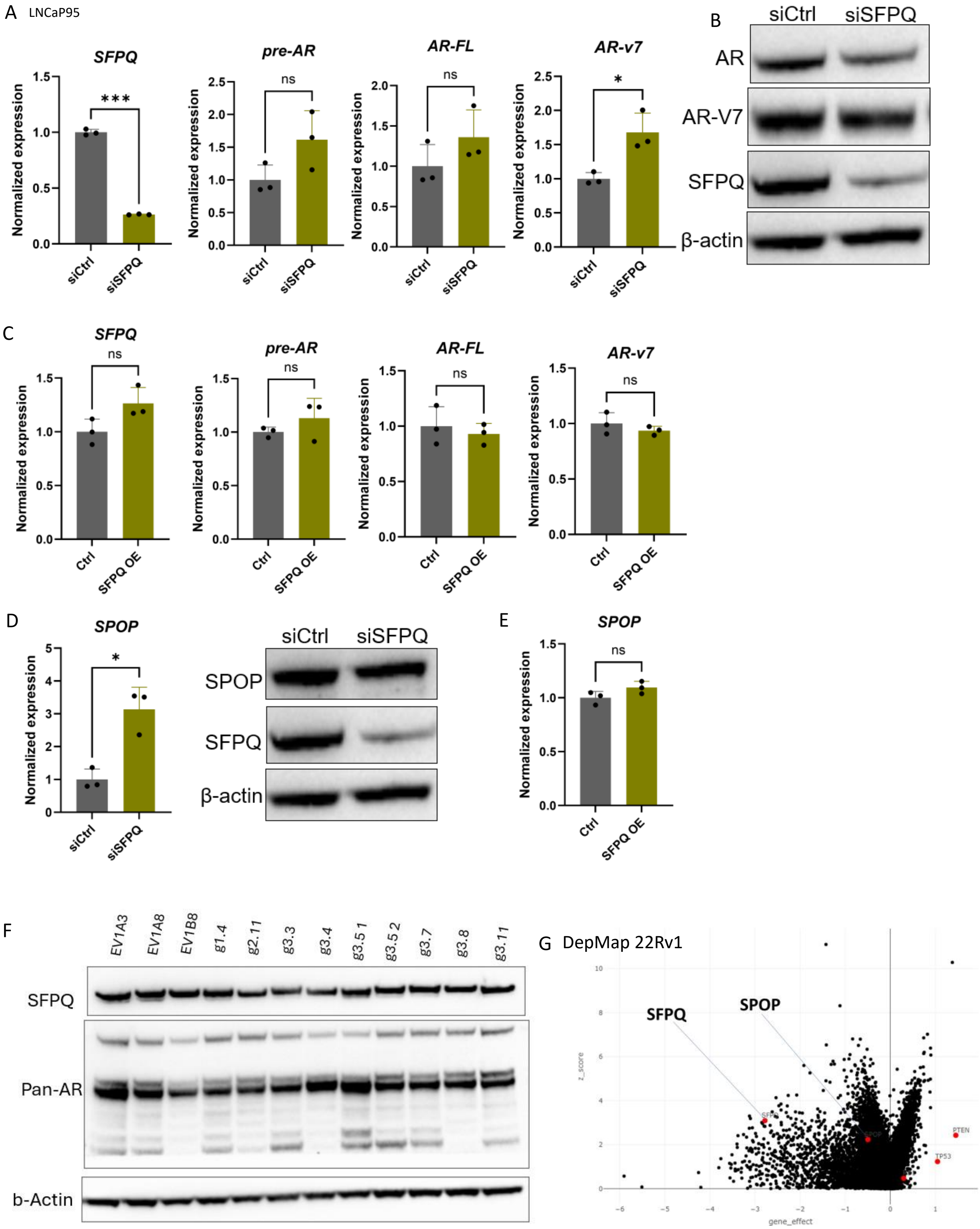

**Supplemental Figure 5. SPOP interacts with SFPQ to regulate AR-V7 expression.**

**(A-F)** SPOP expression analysis in 22Rv1 cells electroporated with siRNA against SFPQ versus siControl (A) or SFPQ overexpressing (OE) plasmid versus control plasmid vector for 24hrs (RT-qPCR) and 48hrs (WB analysis). **(G)** Western blot analysis for unsuccessful SFPQ knock out versus empty vector using CRISPR in 22Rv1 cells. **(H)** DepMap analysis of SFPQ and SPOP loss effects in 22Rv1 cells. Statistical analysis by unpaired t-test. Boxes represent quartiles, error bars represent SEM, and points represent individual biological replicates. p-values <0.05 (*), and <0.01 (**) were considered significant.

Supp. Figure 6

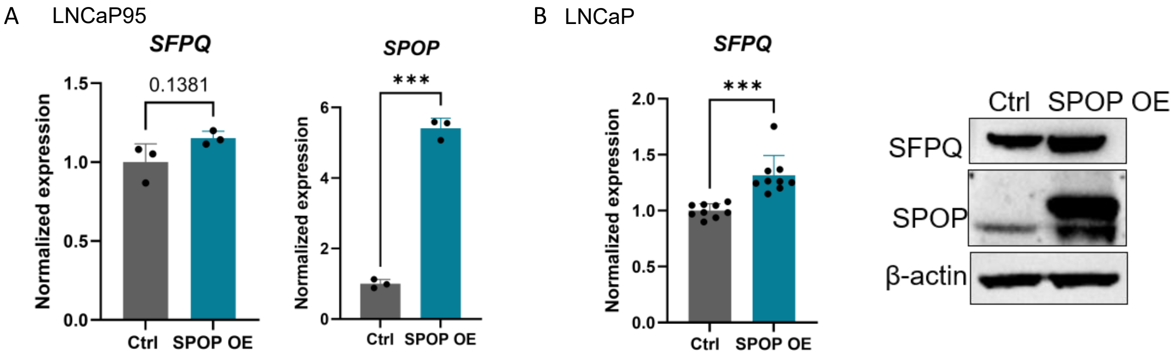


**Supplemental Figure 6. SFPQ is ubiquitinated in a SPOP dependent manner. (A-B)** SFPQ expression analysis in 22Rv1 and LNCaP cells electroporated with SPOP overexpressing (OE) plasmid versus control plasmid vector for 24hrs (RT-qPCR) and 48hrs (WB analysis). Statistical analysis by unpaired t-test. Boxes represent quartiles, error bars represent SEM, and points represent individual biological replicates. p-values <0.05 (*), <0.01 (**), <0.001 (***), and <0.0001 (****) were considered significant.
